# A Large-Scale Experimental Benchmark of Open-Source Generative Antibody Design Methods

**DOI:** 10.64898/2026.12.17.774732

**Authors:** Samuel Sledzieski, Assel Ismoldayeva, Nathan Robertson, Ezra Erives, Nicholas Larus-Stone, Ashu Singhal, Bowen Jing

## Abstract

Generative antibody design methods have proliferated, but comparisons of experimental hit rates are confounded by differences in targets, compute budgets, and binding assays, making community assessment of progress difficult. We introduce a wet-lab benchmark that compares six open-source antibody design methods on the shared task of designing nanobodies against 17 therapeutic targets. We matched the computational and experimental conditions and tested up to 24 designs per panel via surface plasmon resonance (SPR). Of 2,445 designs, 178 bind, with a median apparent *K*_*D*_ of 310 nM. The best methods yield binders for up to 15 of the 17 targets and attain per-design success rates up to 13.8%. Across methods, mean ipTM from an independent cofolding model correlates with per-design success rates (*r* = 0.78) and the fraction of targets with a binder (*r* = 0.92). We also examined the effects of panel selection on framework usage and sequence diversity, the predicted epitope coverage of binders, and differences in sequence and interface properties between designed and natural VHHs. We release all tested sequences and their sensorgrams for community inspection and reanalysis.

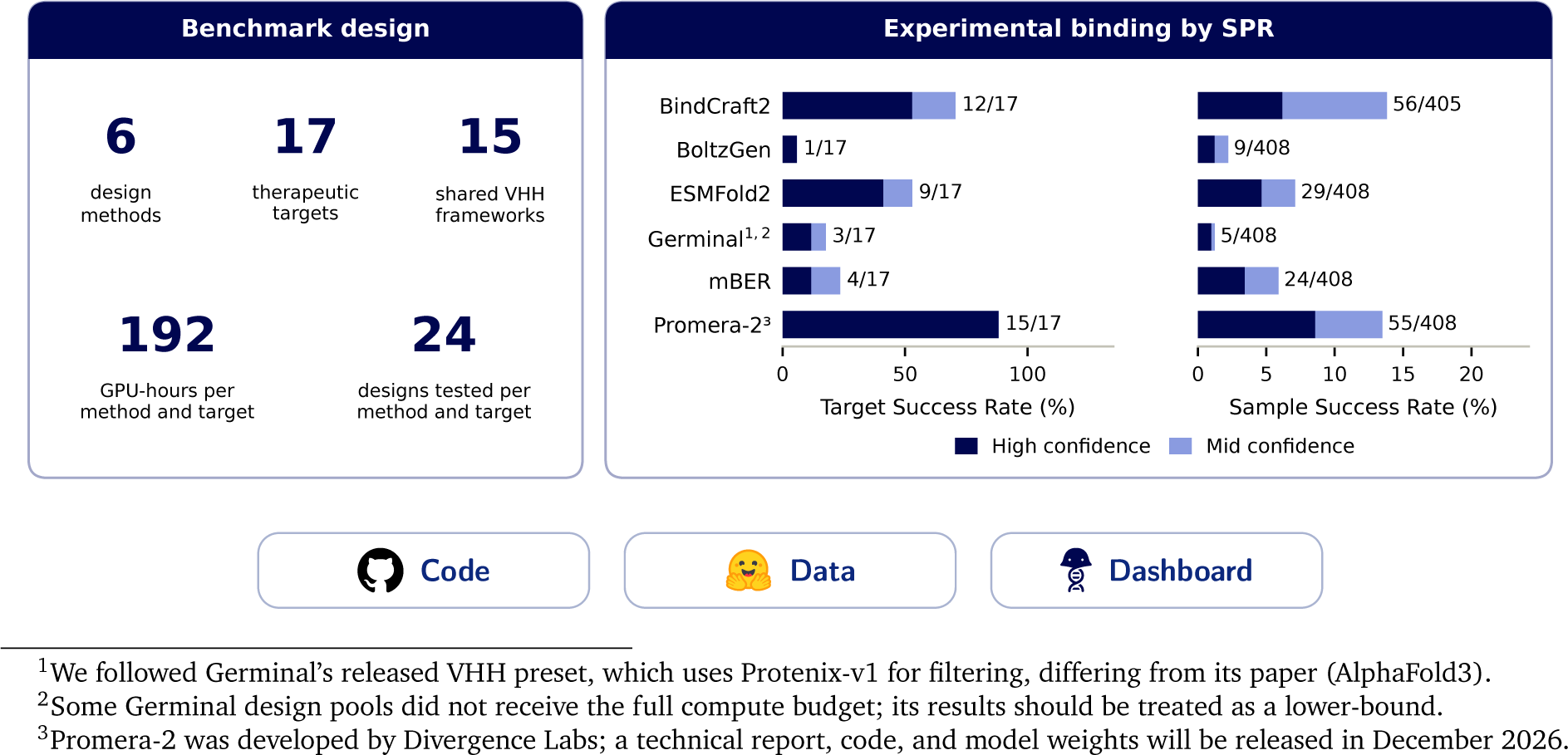

## Introduction

Generative models that can design antibody sequences *de novo* against a specified target promise to revolutionize antibody drug discovery. Unlike traditional discovery workflows, which require weeks to months to nominate hits for binding validation, generative design promises to yield hits from relatively small, computationally nominated panels which are subsequently synthesized and validated. Alongside commercial offerings [1–4], a rich ecosystem of open-source tools has been developed [5–11], indicating the democratization of these commercially and scientifically valuable antibody design technologies.

A clear understanding of the capabilities (relative and absolute) of existing methods is important for the development and deployment of generative antibody design workflows. As researchers continue to improve models and algorithms, benchmarks help prioritize directions and measure progress. Similarly, concrete and well-calibrated expectations can help discovery teams select judiciously among the available methods and accelerate their adoption. However, controlled experimental comparisons of existing techniques are largely absent from the literature, leaving reported hit rates from model releases as the main measure of progress. Several factors of variation confound the interpretation of these hit rates:

1. **Targets, formats, and frameworks**. Methods have been validated on different (typically small) sets of targets and antibody formats (VHH vs scFv). When formats align, methods also differ in antibody frameworks and/or treatment of complementarity-determining region (CDR) lengths.
2. **Computational budget**. Generative design methods often benefit from increasing computation [12], typically by increasing the size of the design pool and saturating *in silico* metrics used for panel nomination. These budgets can become substantial (e.g., 1800–7700 GPU hours for ESMFold2’s reported campaigns [9]). Despite the important impact on success rate, accounting for computational cost is not common practice when comparing design methods.
3. **Experimental techniques, budget, and protocol**. Reported results have varied widely in their experimental validation techniques, ranging from direct BLI/SPR [6, 9], to a pooled prescreen followed by BLI [7], or pooled screening alone [8]. These choices, among others, affect the effective size of the nominated panel and thus target hit rates. Assay protocols, which vary across vendors, can also change the behavior and classification of ambiguous hits [13].
4. **Hit calling**. Even for the same sensorgrams, the rule used to classify ambiguous traces (often done inconsistently across vendors) can bias the reported hit rate [3, 13].
5. **Avidity effects**. Many commercially available reagents are Fc- or GST-tagged, and both tags dimerize [14, 15], which leads to avidity-confounded binding measurements when they are used as the soluble analyte. For example, approximately half of the targets reported in Chai-2 [1] and BoltzGen [6] (low-homology set) appear to be confounded by avidity (Table C11). Natively oligomerizing targets, if not deliberately excluded, can also induce similar effects.

To provide a clear assessment of model performance for the scientific community, we undertook a rigorous, large-scale benchmark of six open-source antibody design methods under identical controlled conditions. In particular, we used equal computational and experimental budgets to validate 24 VHH designs per method and target across 17 therapeutically relevant targets, each selected to avoid known avidity risk factors. We used a common experimental technique (SPR), identical experimental conditions, and the same vendor (GenScript) for all nominated panels. We reanalyzed raw sensorgrams to quantify hit rates and sought to remove traces less supportive of true binding. While we aimed to reflect experimental best practices, we emphasize that the exact hit rates are subject to re-interpretation and thus release all sequences and raw sensorgrams for community inspection and reanalysis.

Our results suggest that substantial progress has been made from earlier methods to more recent ones, with the best methods able to hit a substantial majority of targets within the tested budgets. The relative performance of methods remains well-correlated with *in silico* scores, even as such metrics remain imperfect for predicting individual hits. Nonetheless, the hits are mostly low-to-medium affinity and cover relatively few epitopes, suggesting substantial room for further improvement in both generation and selection.

## Results

### Benchmark design

We benchmarked six antibody design methods on a shared *de novo* nanobody design task. The methods span two broad classes of algorithms: hallucination and diffusion (Table 1). Five hallucination methods generate a binder sequence by gradient descent through a structure predictor. BindCraft2, Germinal and mBER hallucinate through AlphaFold2-Multimer (AF2-M), while ESMFold2 and Promera-2 hallucinate through their own structure prediction trunks. To reduce pathological sequences, BindCraft2 redesigns parts of the sequence with ProteinMPNN [16], while Germinal and mBER add a sequence prior from a protein language model. The sixth method, BoltzGen, uses a diffusion model to generate a backbone and then designs the sequence using an inverse-folding model. We initially also benchmarked RFD4-Proteina, and release sequences and sensorgrams along with describing the methods. However, after careful review of our methods we noted several discrepancies from the published VHH protocol (Methods). As a result, we no longer consider these design pools to be representative and have elected not to report these results. All methods use a co-folding model to score, rank, or filter generated designs.

**Table 1.** Summary of design methods, with any pre-filters or gates on design quality, and the metric by which designs are ranked and a final pool is selected. Full details appear in Methods and Appendix C.1. ^*‡*^We ran and assayed RFD4-Proteina, but our run departed from the published VHH protocol, so we do not report its results (Methods).

| **Method** | **Generation** | **Filters** | **Ranking score** |
|---|---|---|---|
| *Hallucination* |  |  |  |
| BindCraft2 [17] | AF2-Multimer [18] hallucina-tion of the CDRs, then Protein-MPNN [16] redesign | Nine acceptance filters on the AF2-Multimer refold | AF2-Multimer ipDAE |
| ESMFold2 [19] | Hallucination through the ESM-Fold2 design models [20, 21] | None | Mean ipTM over four ESMFold models |
| Germinal [7] | AF2-Multimer hallucination with an IgLM [22] term, then AbMPNN [23] redesign | 11-term filter on the Protenix-v1 [24] cofold | Protenix-v1 ipTM |
| mBER [8] | AF2-Multimer hallucination with an ESM2 [21] sequence prior | ipTM ≥ 0.75 and pLDDT ≥ 0.70 | AF2-Multimer ipTM |
| Promera-2 | Hallucination of the CDRs through the Promera-2 trunk with three refinement rounds | None | Mean CDR ipTM over four Promera-2 scoring checkpoints |
| *Diffusion* |  |  |  |
| BoltzGen [6] | All-atom diffusion of the CDR backbone, then inverse folding | None | BoltzGen’s composite filter with a diversity downselect, on its Boltz-2 [25] cofold |
| RFD4-Proteina<sup>‡</sup> [10] | All-atom flow matching of CDR backbone and sequence to-gether [26, 27] | OpenFold3 [28] interface PAE ≤ 2.0 Å | OpenFold3 interface PAE |

We ran all methods according to default settings, minimizing intervention and customization of released code. We provide full details on model versions, launch settings, and selection criteria in Methods and Appendix C.1.

We selected 17 human protein targets: TGF-*α*, IGF-1, IL-13, GM-CSF, FGF-1, IL-20, IL-1*β*, IL-18, IFN-*α*2, IL7RA, PD-L1, CD33, Mesothelin, TrkA, LAG-3, CSF1R and DLL4 (Figure 1A, Table 2). This subset of OpenTargets was chosen to evaluate model performance against diverse and challenging targets of therapeutic interest, while remaining assay-compatible and free of avidity risks (Methods).

**Table 2.**
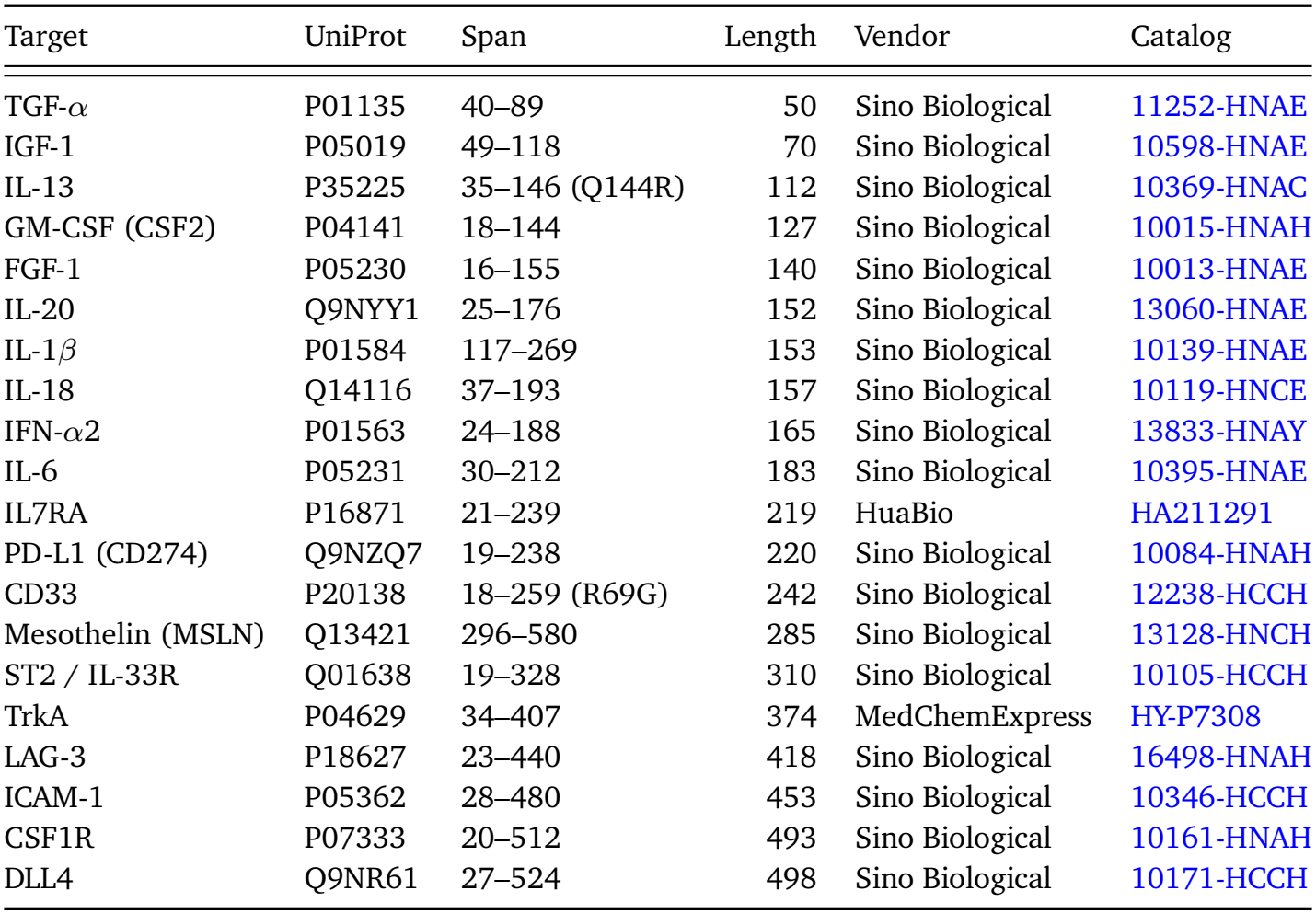
Benchmark targets. Span and length refer to the design construct, in UniProt residue numbering. A residue in parentheses is a natural variant carried by the construct.

**Figure 1.**
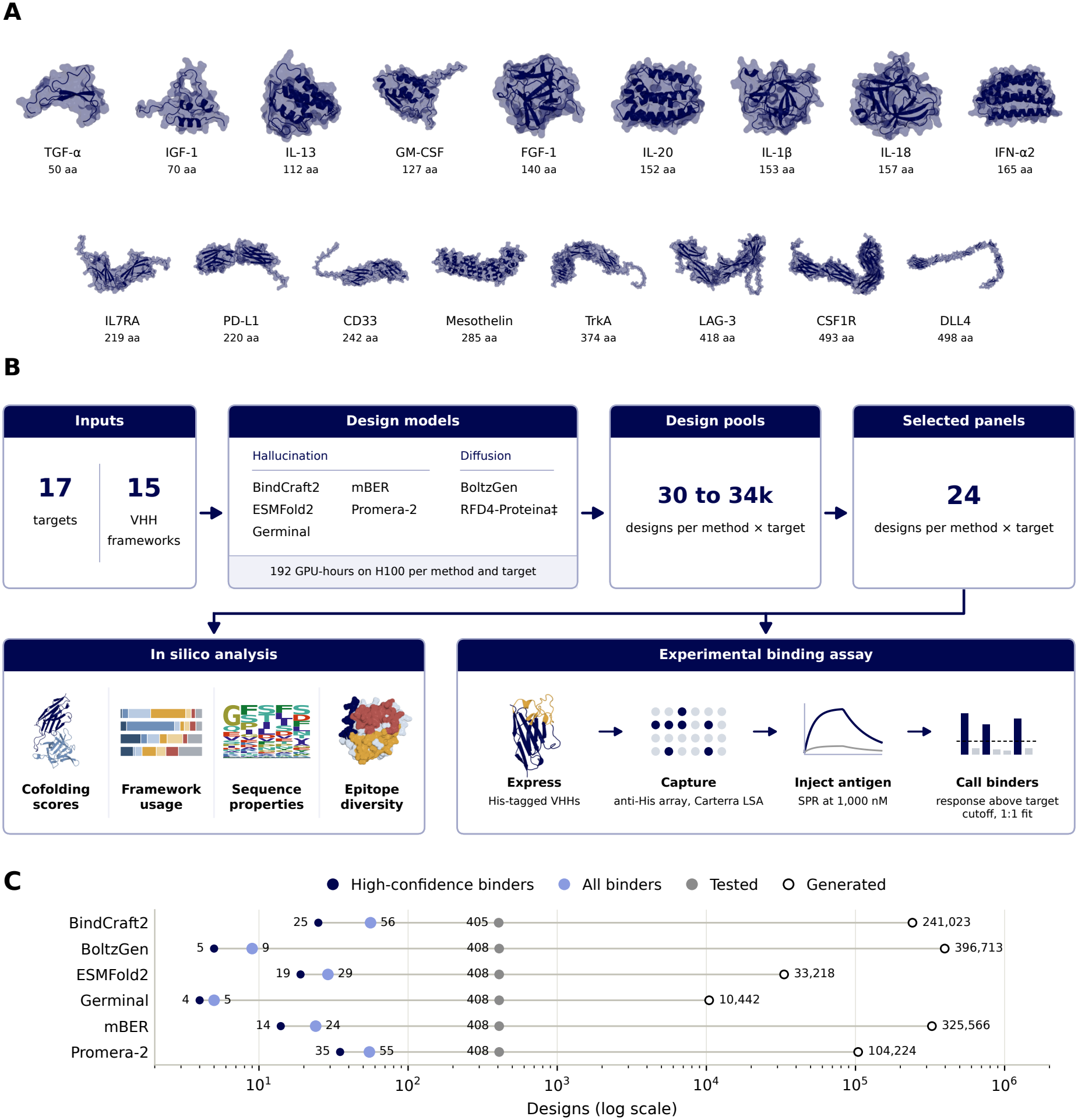
Overview of the benchmark. **(A)** The 17 AlphaFold DB target crops used for design, ranging in length from 50 to 498 amino acids. **(B)** Benchmark flowchart. To enable fair comparison of methods, we standardized the framework set, CDR lengths, computational design budget, and experimental protocol. ^‡^We ran and assayed RFD4-Proteina, but our run departed from the published VHH protocol, so we do not report its results (Methods). **(C)** Results at-a-glance: for each method, we show the total pool size relative to the panel size, and the number of called binders and high-confidence binders. Sequences and sensorgrams are released in full to encourage independent re-analysis of calls.

To eliminate confounding sources of variation from frameworks and CDR lengths, each method designed from a fixed set of 15 VHH frameworks taken from clinical and development-stage nanobody therapeutics (Table 3 and Figure 6 and Methods), along with fixed CDR lengths matching the parent antibody. We allocated 192 H100 GPU hours per method and target (Figure 1B). From each pool, we selected 24 designs for experimental testing following each method’s own selection criteria (Table 1). Where fewer than 24 designs passed a method’s own filters, we backfilled the panel with its next designs by interface confidence: ipTM for BindCraft2 and Germinal (Appendix C.3).

**Table 3.**
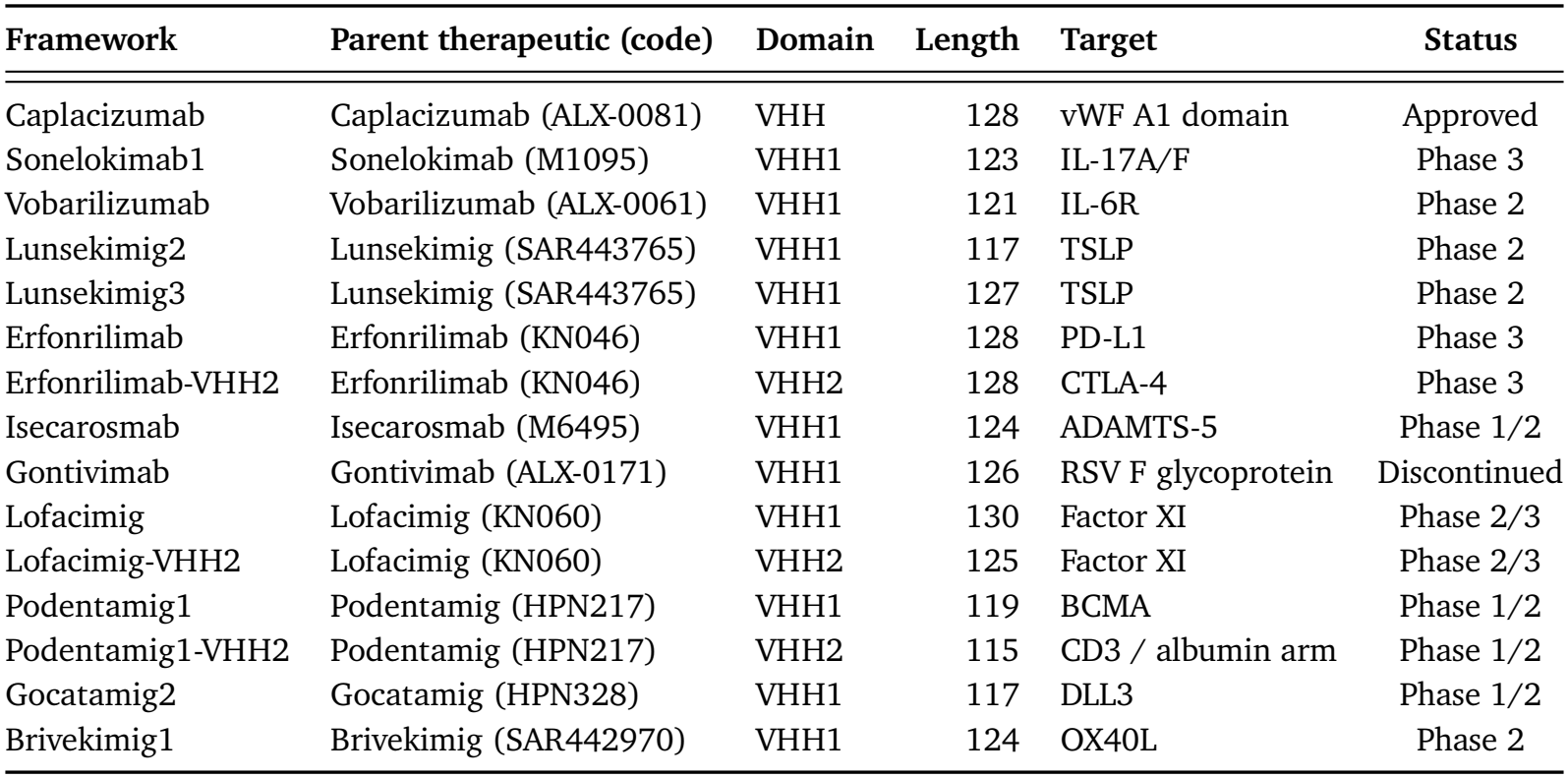
The 15 VHH frameworks. Each is a VHH domain of a clinical or development-stage nanobody therapeutic in Thera-SAbDab [33] with its three CDRs removed.

| **Framework** | **Parent therapeutic (code)** | **Domain** | **Length** | **Target** | **Status** |
|---|---|---|---|---|---|
| Caplacizumab | Caplacizumab (ALX-0081) | VHH | 128 | vWF A1 domain | Approved |
| Sonelokimab1 | Sonelokimab (M1095) | VHH1 | 123 | IL-17A/F | Phase 3 |
| Vobarilizumab | Vobarilizumab (ALX-0061) | VHH1 | 121 | IL-6R | Phase 2 |
| Lunsekimig2 | Lunsekimig (SAR443765) | VHH1 | 117 | TSLP | Phase 2 |
| Lunsekimig3 | Lunsekimig (SAR443765) | VHH1 | 127 | TSLP | Phase 2 |
| Erfonrilimab | Erfonrilimab (KN046) | VHH1 | 128 | PD-L1 | Phase 3 |
| Erfonrilimab-VHH2 | Erfonrilimab (KN046) | VHH2 | 128 | CTLA-4 | Phase 3 |
| Isecarosmab | Isecarosmab (M6495) | VHH1 | 124 | ADAMTS-5 | Phase 1/2 |
| Gontivimab | Gontivimab (ALX-0171) | VHH1 | 126 | RSV F glycoprotein | Discontinued |
| Lofacimig | Lofacimig (KN060) | VHH1 | 130 | Factor XI | Phase 2/3 |
| Lofacimig-VHH2 | Lofacimig (KN060) | VHH2 | 125 | Factor XI | Phase 2/3 |
| Podentamig1 | Podentamig (HPN217) | VHH1 | 119 | BCMA | Phase 1/2 |
| Podentamig1-VHH2 | Podentamig (HPN217) | VHH2 | 115 | CD3 / albumin arm | Phase 1/2 |
| Gocatamig2 | Gocatamig (HPN328) | VHH1 | 117 | DLL3 | Phase 1/2 |
| Brivekimig1 | Brivekimig (SAR442970) | VHH1 | 124 | OX40L | Phase 2 |

### Design pools and selection

Even with the matched generation budget, the total pool size is highly variable between methods, reflecting the wide range of design throughputs (Figure 2A and B). Hallucination methods, which require multiple structure prediction passes to generate each design, have smaller pools. Germinal and mBER further apply early stopping and prefiltering criteria that reduce eligible design pool sizes. Germinal has the smallest median pool size (271), partly due to technical issues that left 10 benchmark targets with effective GPU-hours below 75% of the compute budget (Appendix C.2). On the other hand, the diffusion-based method BoltzGen generates the largest pools, with a median of 24,519 designs. Figure 1C compares generated, tested, and binder counts for each method.

**Figure 2.**
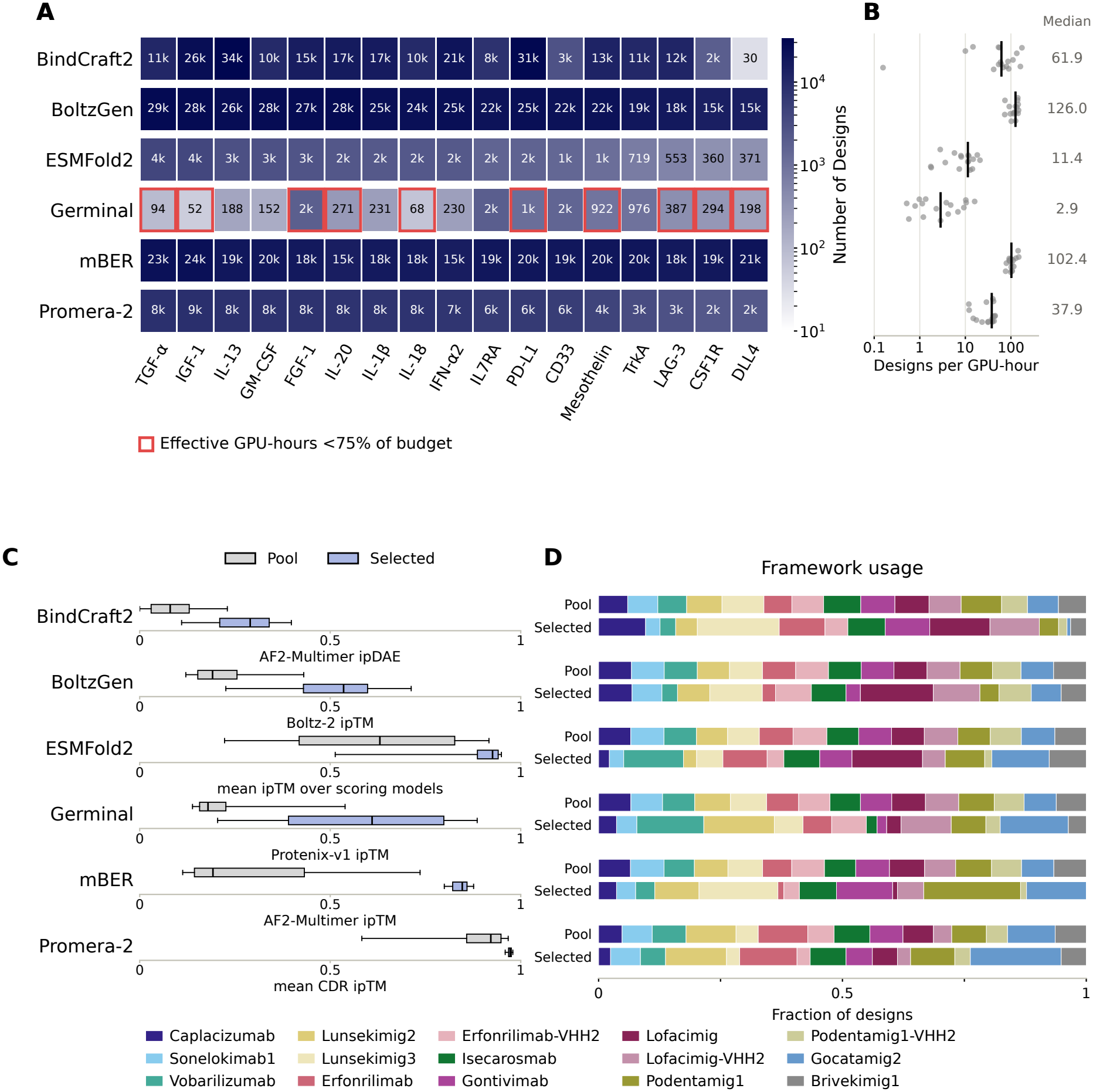
Design pools and selected panels. **(A)** Pool sizes by target. Red outlines mark Germinal runs with effective GPU-hours below 75% of budget (Appendix C.2). **(B)** Designs per GPU-hour, with methods in the row order of A. For Germinal, we used effective GPU-hours (Table C9). Points show targets and bars give the median across targets. **(C)** Native scores before and after selection. Boxes span the interquartile range and whiskers the 5th–95th percentiles. BoltzGen’s Boltz-2 ipTM is one term of its composite selector. **(D)** Framework usage before and after selection, with methods in the row order of C. In general, selection reduces framework diversity.

Three methods applied hard filters before their final ranking and selection (Table 1). In cases where fewer than 24 designs passed all filters, we filled the panel with designs based on ipTM score. This backfill was required for 4 targets for BindCraft2 (CSF1R, DLL4, LAG-3 and TrkA) and for every target for Germinal. The resulting panels contain 24 sequences for all methods and targets, with the exception of BindCraft2 on DLL4 (21 sequences). Details on gate criteria, failure rate, and fill selection are in Appendix C.3.

The final selection of 24 designs per target strongly enriches for designs with a high ranking score, relative to the full design pool (Figure 2C). Panel selection also changes the distribution of frameworks across designs (Figure 2D). Each framework represents between 3.7% and 10.3% of every method’s design pool, where an equal split gives each framework 6.7%. However, the selected panels are markedly less balanced. For example, 20% of the designs that mBER selected across all targets use Podentamig1. Of the six methods, five use all 15 frameworks in their selected designs; mBER omits one. We show the distributions of framework usage for all methods and targets in Figure B2.

### SPR binding assays

Experimental panels were expressed as His-tagged VHHs and measured by SPR on a Carterra LSA (GenScript). For each target, the selected designs were captured on an anti-His sensor array, and the antigen was injected over the array at a single concentration of 1,000 nM. We called a design a binder when its endpoint response after reference subtraction was at least 10% of the response expected for its target at saturation (assuming 100% active fraction) and its apparent *K*_*D*_ from a fit of the sensorgram was at or below 100 µM. The *K*_*D*_ limit removes sensorgrams that appear to be bulk shift artifacts (Figure 3E). A binder with a response of at least 25% of saturation is a high-confidence binder, and the other binders are mid-confidence (Methods).

**Figure 3.**
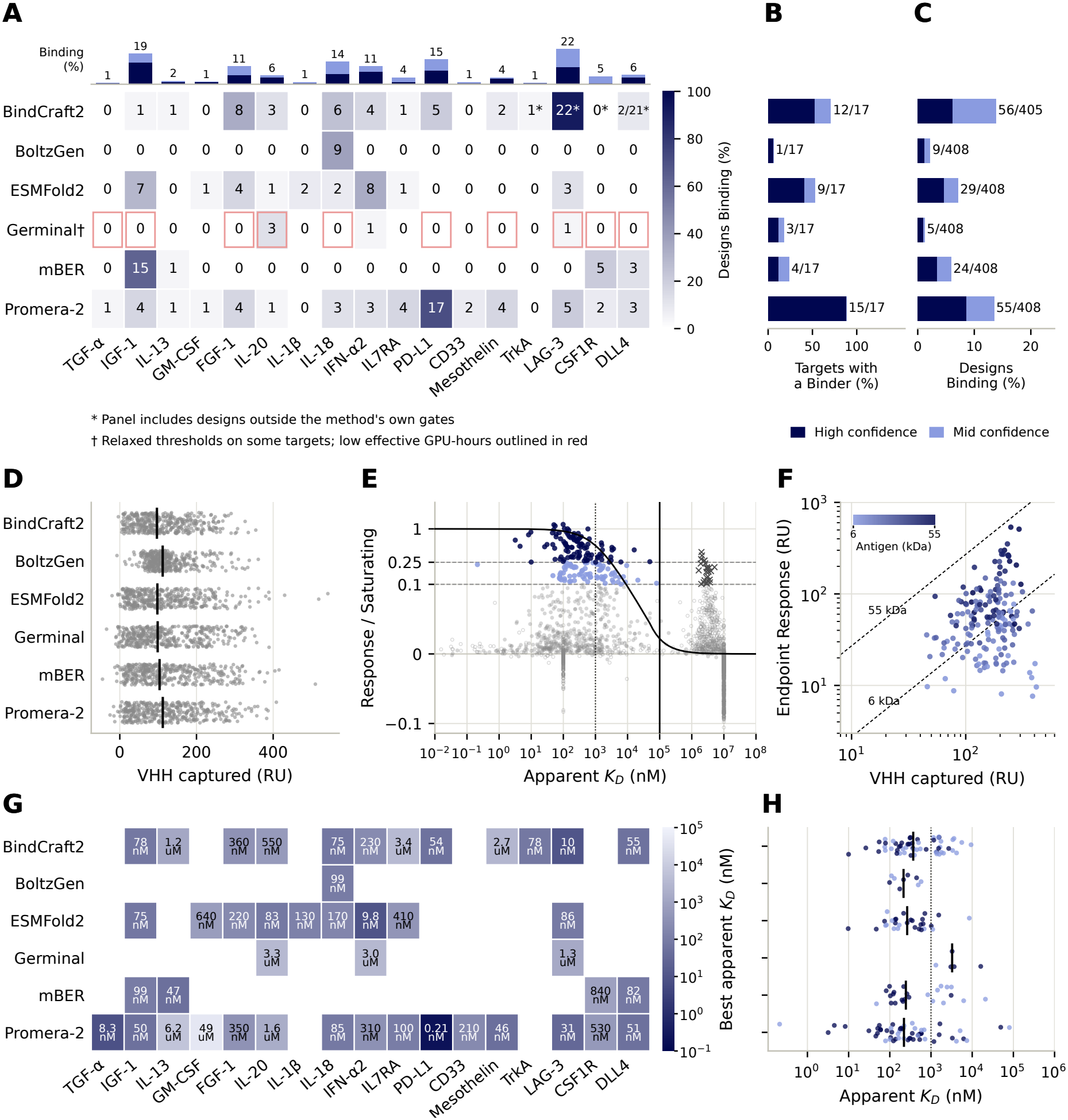
SPR binding by method and target. **(A)** Binder counts by method and target. Cells summarize 24 tested designs unless a denominator is shown. Red outlines mark Germinal runs with effective GPU-hours below 75% of budget (Appendix C.2). **(B, C)** Target and sample success rates by method, respectively, with methods in the row order of A. **(D)** VHH capture for all tested designs. Bars are method medians. **(E)** Apparent *K*_*D*_ from our 1:1 fits versus response relative to saturation using a fixed 100%-active response for each target. The solid curve shows the expected equilibrium response for 1:1 binding at 1,000 nM antigen with a 100% active fraction. **(F)** Endpoint response versus VHH capture for binders. Dashed lines show full occupancy at 70% active VHH for the lightest and heaviest antigens, using the median VHH mass, as a guide; the binder call uses the fixed 100%-active response of E. **(G)** Lowest apparent *K*_*D*_ among all binders. Apparent *K*_*D*_ values above the assay concentration have limited resolution. **(H)** Apparent affinity for binders from our 1:1 fits, with methods in the row order of G. Bars are method medians. Dotted lines in E and H mark the antigen concentration.

Binders occur in 44 of 102 method–target pairs (43.1%), including for all 17 targets and all six methods (Figure 3A). Success rates vary among methods and targets. Promera-2 and BindCraft2 are the top-performing methods, with Promera-2 yielding hits against the most targets (15/17 = 88.2%) (Figure 3B), while BindCraft2 has the highest sample success rate (56/405 = 13.8%) (Figure 3C). In the next tier, ESMFold2 and mBER have similar sample success rates, although ESMFold2 has binders for more than twice as many targets. Germinal and BoltzGen are the lowest-performing methods in this benchmark. In Figure A6, we show how these success rates vary with the endpoint-response cutoff. Across targets, the fraction of tested designs that bind ranges from 0.7% for TGF-*α* and TrkA to 21.5% for LAG-3 (Figure 3A). Within methods, hits also tend to concentrate on a few targets: 17 of Promera-2’s 55 are against PD-L1 and 22 of BindCraft2’s 56 against LAG-3.

VHH capture levels also vary among designs and methods. In particular, hallucination methods have a greater fraction of low-capture designs than BoltzGen (21–26% versus 2% below 50 RU, Figure 3D). This is an expected outcome of a diffusion method more faithfully emulating natural sequence distributions as a result of its training objective. Figure 3F shows the binders’ endpoint responses against their VHH capture.

Our analysis includes all tested designs, including those used to complete panels when fewer than 24 designs passed a method’s filters (Methods). Notably, BindCraft2 has a 22/24 hit rate on LAG-3, although none of its designs passed native filters on this target; this suggests that in some cases the filters may be too stringent and remove successful binders. Figure A5 and Table A1 report success rates restricted to the designs that met each method’s gate where possible (Appendix A.2).

The binders have a median apparent *K*_*D*_ of 310 nM (Figure 3H and Table A2). We treat *K*_*D*_ values as approximate because we used a single antigen concentration for the fits. Figure 3G shows the lowest apparent *K*_*D*_ among all binders for each method and target. Only 4 targets have hits with apparent *K*_*D*_ below 10 nM, produced by BindCraft2, ESMFold2, and Promera-2. Germinal has only weak binders in this evaluation, with apparent *K*_*D*_ above 1 µM for each of its 5 binders.

To assess reproducibility across vendors, we repeated the PD-L1 measurements at Sino Biological (Appendix A.6). Endpoint responses across 120 shared designs have a Pearson correlation of 0.50. A Sino RU cutoff chosen to maximize agreement reproduces 14 of the 17 GenScript binder calls among these designs, with a Jaccard similarity of 0.70.

### In silico predictors of binding

We sought to characterize if *in silico* structural confidence and other metrics could predict binding success or differences in success rate between methods and/or targets. To do so, we cofolded each selected design with its target using Mol-1 [29]. No method used Mol-1 for design or scoring, so this evaluation is independent of panel selection. Figure 4A shows the Mol-1 ipTM distributions of tested designs, and the correlations with each model’s own ranking score. Figure 4G summarizes how predictive Mol-1 ipTM and each method’s own score are when ranking designs, targets, or methods.

**Figure 4.**
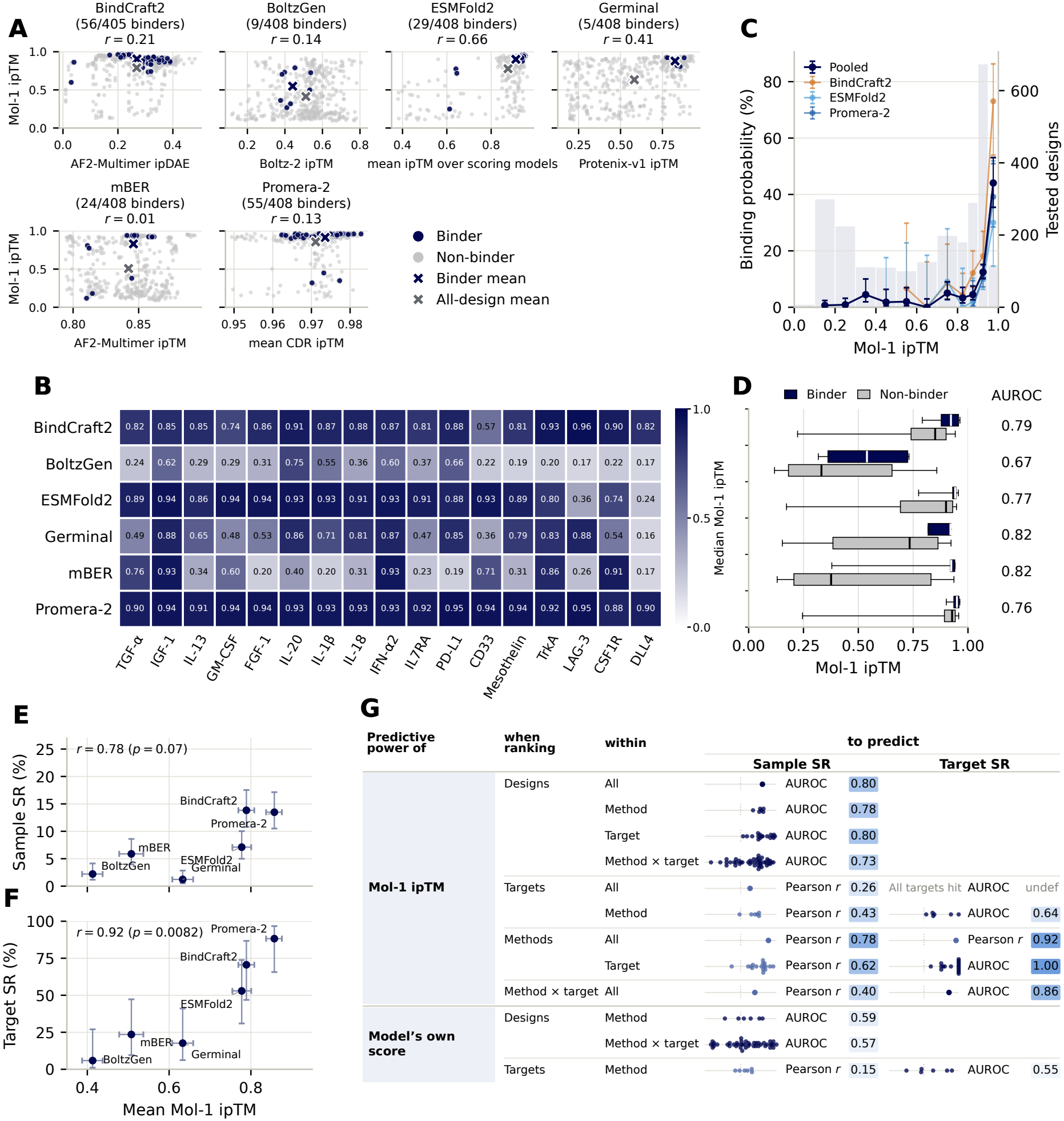
Mol-1 confidence and predictors of binding. **(A)** Native score versus Mol-1 ipTM for tested designs. Pearson *r* uses the native scores in their ranking direction. **(B)** Median Mol-1 ipTM for selected designs by target and method, with up to 24 designs per cell. BindCraft2 has 21 designs on DLL4. **(C)** Mol-1 ipTM calibration against SPR binding. Bins have width 0.1 up to 0.8 and 0.05 from 0.8 to 1.0. The histogram pools all tested designs. Method curves are shown for the three methods with the most binders. Curves for the other three methods are left out for readability (binder counts in A). **(D)** Mol-1 ipTM distributions for binders and non-binders, with methods in the row order of B. Whiskers show the 5th–95th percentiles. AUROC pools targets within each method. **(E, F)** Mean Mol-1 ipTM versus sample and target success rates by method. **(G)** Sample and target success against Mol-1 ipTM, averaged over tested designs for each aggregate. Target success indicates whether a target or method–target panel yielded at least one binder. For each method, target success rate is the fraction of targets with a binder. The model’s own score ranks designs within methods or panels, and targets within methods by panel mean. Labels give the median when multiple estimates are shown. Within-panel AUROC uses the 44 panels that have both binders and non-binders.

Across all 2,445 tested designs, Mol-1 ipTM distinguishes binders from non-binders with an AUROC of

0.80. Figure 4C shows the binding probability as a function of Mol-1 ipTM, or a *calibration curve*. This binding probability attains 44.1% in the highest ipTM bin (*>* 0.95), compared with 7.3% across all tested designs. Intriguingly, calibration appears to vary by method. In the highest bin, the binding rates are 73% for BindCraft2, 39% for Promera-2, and 30% for ESMFold2 (permutation test shuffling binder calls within targets, *p* = 0.00036). Within methods, Mol-1 ipTM also separates binders from non-binders, with pooled-target AUROCs ranging from 0.67 to 0.82 (Figure 4D). On the other hand, Mol-1 ipTM correlates only weakly with apparent *K*_*D*_ among binders (Spearman *ρ* = −0.16, Figure A8B).

Next, we compared each method’s mean Mol-1 ipTM across tested designs with its experimental success rates. Both the sample and target success rates are positively correlated with mean ipTM across the six methods (sample success, *r* = 0.78, *p* = 0.07, Figure 4E; target success, *r* = 0.92, *p* = 0.0082, Figure 4F). Hence, confidence metrics can serve as a useful proxy for experimental success rates when benchmarking design methods *in silico*, even if they are imperfect oracles at the design level.

Predicting whether a target will succeed for a given method could help set realistic expectations and inform how many designs to test. However, across targets, mean ipTM has only a weak association with the sample success rate pooled across methods (*r* = 0.26, *p* = 0.31; Figure A8D). Within methods, mean ipTM also has weak discrimination ability to identify successful from unsuccessful targets (median AUROC 0.64, Figure 4G). We then examined several additional structural, biophysical, and model confidence features (Appendix A.3) for their ability to predict successful targets. Length-normalized glycosylation appears weakly negatively correlated and surface charge density weakly positively correlated with target-level sample success rate, although no relationships reach statistical significance. On the other hand, when ranking methods within each target, mean ipTM accurately discriminates methods with a binder above those without one, with a median AUROC of 1.00 (Figure 4G). Hence, predicting the relative performance of a design model remains substantially easier than predicting on which targets it will succeed or fail.

As expected, since we used each method’s own score for selection, it shows little additional predictive power among the selected designs (Figure 4G).

### Sequence and epitope diversity

Beyond binding, a useful antibody generative model should produce diverse hits that cover a large proportion of the accessible surface area, to enable mechanisms requiring epitope specificity or geometric control. We analyzed the nominated panels from the design methods for sequence-level and structural diversity. In particular, we used the Vendi score [30] to quantify the effective number of CDR sequences among a set of sequences or the effective number of epitopes among a set of predicted structures (Methods).

Figure 5A shows the effective number of CDR sequences for random samples of 24 designs from the design pools and for the nominated panels, summarized as medians across targets. Hallucination methods have higher diversity in their design pools than BoltzGen. Selection noticeably reduces diversity in the final nominated panels for BoltzGen, Germinal, and mBER. Indeed, adjusting for sequence redundancy in the actual hits gives only 2.1 effective binders for BoltzGen’s 9 hits and 6.2 for mBER’s 24 hits across all targets (Figure 5B).

**Figure 5.**
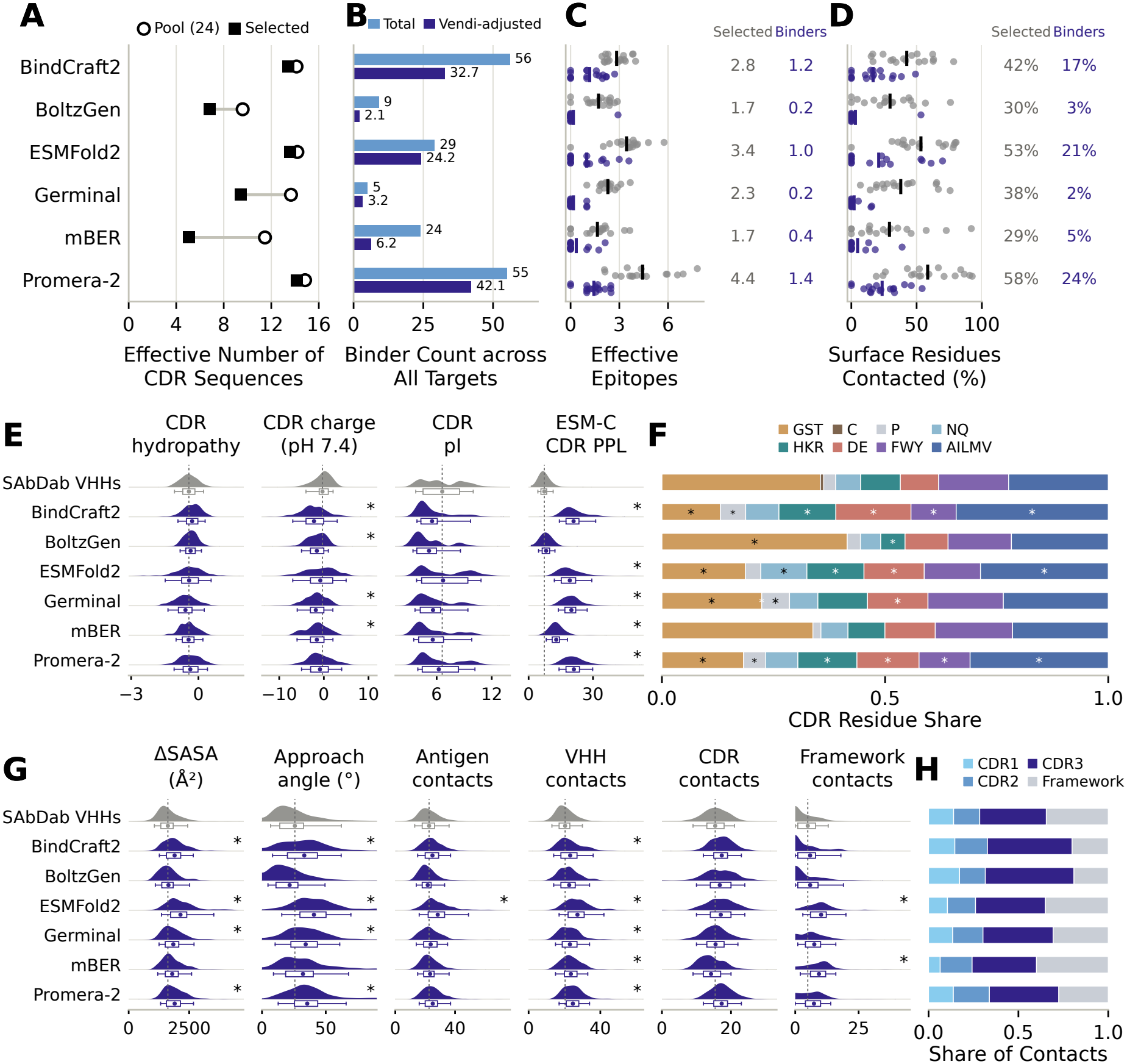
CDR properties, sequence diversity, and epitope diversity. **(A)** Effective number of distinct CDR sequences (Vendi score of CDR identity) among 24 designs drawn at random from the pool (circles, mean of ten draws) and the 24 selected designs (squares). Circles and squares show medians across the 17 benchmark targets. **(B)** Total SPR binders and Vendi-adjusted binders, the CDR sequence Vendi score of each method’s binders summed over targets. **(C)** Effective epitopes (Vendi score of footprint overlap). **(D)** Antigen surface coverage. Coverage uses the union of footprints over residues with relative solvent accessibility above 25% in the AF2 design crop. In C and D, selected designs have Mol-1 ipTM of at least 0.7, and binders are all SPR binders, whatever their Mol-1 ipTM. Dots represent targets and bars give means across targets. Method–target pairs with no qualifying designs score zero. Footprints count antigen residues within 5 Å of the VHH in at least three of five Mol-1 cofolds. **(E)** CDR1–3 hydropathy, side-chain charge at pH 7.4, pI of the concatenated CDRs treated as a peptide, and ESM-C 6B masked pseudo-perplexity with full VHH context. **(F)** Mean CDR residue fractions by class. **(G)** Interface metrics from one Mol-1 cofold per design or an experimental SAbDab complex. ΔSASA is the area buried across both partners. Approach angle is measured relative to the normal of a plane fitted to antigen contact C*α* atoms. Contacts count distinct residues within 5 Å. In E and G, dots and dashed lines mark cohort and SAbDab means, respectively. Boxes span quartiles and whiskers span the 5th–95th percentiles. In E–G, asterisks mark means outside the corresponding SAbDab interquartile range [31, 32]. (H) VHH contact shares by region, averaged over high-ipTM designs within targets and then over targets. The SAbDab row averages 896 experimental complexes.

Similar trends hold for structural diversity. Among nominated designs with Mol-1 ipTM of at least 0.7, Promera-2 covers the most effective epitopes (4.4) and the most target surface (58%) on average, followed by ESMFold2 and BindCraft2 (Figure 5C and D, Appendix B.3 and Figures B5 and B6). Binder sets are less diverse, with no method successfully hitting more than two epitopes per target on average (Figure 5C, Appendix A.4 and Figures A9 and A10). Individual binder panels cover more than half the predicted antigen surface in only 6 cases (Figure 5D).

To test for epitope bias in binder conversion, we compared sets of successful binders with equally sized random subsets of their panels. In 17 of the 29 method–target pairs with at least two high-ipTM binders, the binders have a lower epitope Vendi score than the same number of high-ipTM designs drawn at random from the panel, and a higher one in 10 (2 are tied). The mean difference in Vendi score is −0.15 (two-sided sign test over the pairs that differ, *p* = 0.25).

To ask whether different methods hit the same regions of an antigen, we pooled the predicted footprints of high-ipTM binders from ESMFold2, Promera-2, and BindCraft2. We considered the 12 targets with such binders from at least two of these methods and weighted each exposed residue by its solvent-accessible surface area. The pooled footprints cover 46.0% of the exposed surface area on average, compared with 56.5% expected under independence. Observed coverage is lower than expected on 11 of 12 targets, indicating that methods are more likely to hit overlapping regions.

### Sequence and interface features

To better understand the distribution of designed sequences and poses, we compared the selected designs with reference SAbDab VHHs across several sequence and interface properties (Figure 5E–H). Median ESM-C pseudo-perplexity (a measure of sequence unnaturalness) is significantly higher for CDR sequences from all five hallucination methods (12.6–20.5) than for SAbDab (6.9). BoltzGen is closer to the reference (8.0, Figure 5E and Figure B3). It also follows the reference most closely in their amino acid frequencies at individual IMGT positions (Appendix B.2 and Figure B4). All design methods tend to produce more acidic CDRs, with a mean isoelectric point (pI) of 5.8 across designs compared with 6.6 for SAbDab. In SAbDab, 38% of CDR sets are basic (pI *>* 7). This fraction is closest to the reference in ESMFold2 and Promera-2 designs (40% and 29%, respectively, Figure 5E); no other method exceeds 21% basic CDRs. While CDR hydropathy is broadly similar across cohorts (Figure 5E), several methods favor aliphatic residues over aromatics relative to the reference (Figure 5F). Due to these sequence idiosyncrasies, a classifier can easily identify the design method from sequence features (Appendix B.2).

In terms of structural features, predicted VHH-antigen interfaces designed via hallucination appear to be more extensive than those of SAbDab VHHs. For those five methods, designed panels bury more surface area, averaging 1,916 Å^2^ compared to 1,619 Å^2^ in the reference. This is also reflected in a larger number of VHH residues (24.3 vs. 20.4) and CDR residues (16.3 vs. 15.4) contacting the target (Figure 5G and Figure B3). Intriguingly, hallucination methods also produce more “side-on” interfaces, with larger approach angles from the surface normal (35.2° vs. 25.8°, where 0° means the VHH is perpendicular to the interface) and more framework contacts (8.1 vs. 4.9). Indeed, only 0.25% of ESMFold2 nominated designs have zero framework contacts, compared to 15.3% in the SAbDab reference. On the other hand, BoltzGen falls within the SAbDab interquartile range for both mean buried surface area and mean approach angle (Figure 5G).

## Discussion

There has recently been substantial progress in *de novo* generative nanobody design, but inconsistent reporting practices make it difficult to understand the absolute and relative performance of different models, and thus to properly deploy them within antibody discovery workflows. We addressed this uncertainty by designing a large-scale experimental benchmark of open-source antibody design methods on a common nanobody design task. By holding framework choice and compute budget fixed, and by standardizing experimental protocols and binder calls, we were able to evaluate each method on equal footing. Encouragingly, several methods achieve high success rates on small (24-sample) panels even across diverse and challenging targets. BindCraft2, Promera-2 and ESMFold2 have binders among 13.8%, 13.5% and 7.1% of their tested designs, and on 12, 15 and 9 of the 17 targets. *In silico* scores of selection panels with Mol-1 closely track experimental success rate, suggesting that computational oracles do offer a promising avenue for further improvement of design methods.

This benchmark reveals that there is still substantial room for improvement in nanobody design with open-source methods. Per-target success rates are highly variable, and several therapeutically relevant targets remain difficult to hit within this limited compute budget. Success is also skewed by a few highly successful targets: 22 of BindCraft2’s 56 binders are against LAG-3, 17 of Promera-2’s 55 against PD-L1 and 15 of mBER’s 24 against IGF-1. Most binders are low-to-medium affinity and would need to undergo rounds of maturation before they are viable therapeutic candidates. In this benchmark we did not provide a target epitope to any model, but epitope diversity remains low in selected panels and among binders, which can hinder efforts to elicit a specific functional effect upon binding.

We note several limitations or caveats with our approach. Apparent affinities come from a single antigen concentration and are thus approximate. A concentration series, while more expensive, could help resolve those affinities. In addition, we did not test the binders against unrelated antigens, so the assay does not measure specificity, and we repeated measurements at a second vendor on one target only (PD-L1). We also did not measure any properties beyond binding, such as expression yield, stability, and other characteristics essential in antibody drug development. Several Germinal pools were generated using fewer than the allocated compute hours due to technical issues, so its performance should be read as a lower bound. We also note that our benchmark compares full design pipelines, not just the generative models at their heart. Thus, choices of sampling and filtering are often as important as those models in determining the final success rate, and present an important research path beyond generative model improvement. Finally, due to licensing restrictions, we did not benchmark closed-source or proprietary methods and are thus unable to compare them with open-source methods. Despite these caveats, we believe these efforts can help establish a standard for evaluating antibody design methods on nanobody design tasks. To our knowledge, our standardized benchmark is the first to compare these methods experimentally under matched conditions, enabling informed decisions in antibody discovery and design workflows. By releasing code, sequences, and sensorgrams, we encourage the community to engage with these benchmarking efforts to push forward the frontier of generative nanobody design.

## Methods

### Targets

We assembled a panel of twenty human antigens to test design against both cell-surface and soluble targets of therapeutic interest. We started with 242 antibody-accessible human proteins in Open Targets (release 26.09) and ranked them by the number of distinct antibody and antibody–drug conjugate programs mapped to each target. We screened candidates in rank order to select ten membrane-derived extracellular domains and ten soluble proteins. We checked the selected constructs for sequence redundancy and avoided pairs of soluble ligands that signal through the same receptor chain. For example, we chose GM-CSF over IL-5 because both signal through the common beta chain.

We screened catalog constructs for compatibility with SPR. Since the sensor captures His-tagged VHHs, we excluded His-tagged antigens. We also excluded biotinylated proteins, Fc and GST fusions, virus-like particles, and known self-associating constructs that could introduce avidity effects. We selected one construct per target, with a length limit of 512 residues. Table 2 lists the constructs ordered and the residue spans used for design.

For each target structure we took the AlphaFold DB model (AF-⟨UniProt⟩-F1) and cropped it to the vendor construct. The crop served as the target input for the methods that condition on structure (BindCraft2, BoltzGen, Germinal, mBER and RFD4-Proteina). We treated a crop with a mean pLDDT above 85 as a confident reference, since a less reliable structure is a weaker starting point for those methods. 16 of the 20 crops meet this, and the other 4 are IGF-1 (68.7), TGF-*α* (73.2), TrkA (82.7) and LAG-3 (84.0). We designed against every crop, confident or not.

We retained 17 of the 20 targets in the primary binding analysis. We excluded ICAM-1, ST2, and IL-6 because GenScript observed nonspecific adsorption of these antigens to the SPR sensor surface.

### Frameworks

We used one shared pool of 15 VHH frameworks for every method. We took the VHH domains of clinical and development-stage nanobody therapeutics from the Thera-SAbDab therapeutic-antibody database [33] and removed the three CDR loops, keeping only the framework. Table 3 gives the parent therapeutic, its target and its clinical status for each, and Figure 6 shows their structures. We folded each parent VHH domain, CDRs included, once with ColabFold [34] (AlphaFold2 [35] monomer with a multiple sequence alignment, or MSA). For each design we drew one framework uniformly at random and kept its CDR lengths, so only the CDRs were designed.

**Figure 6.**
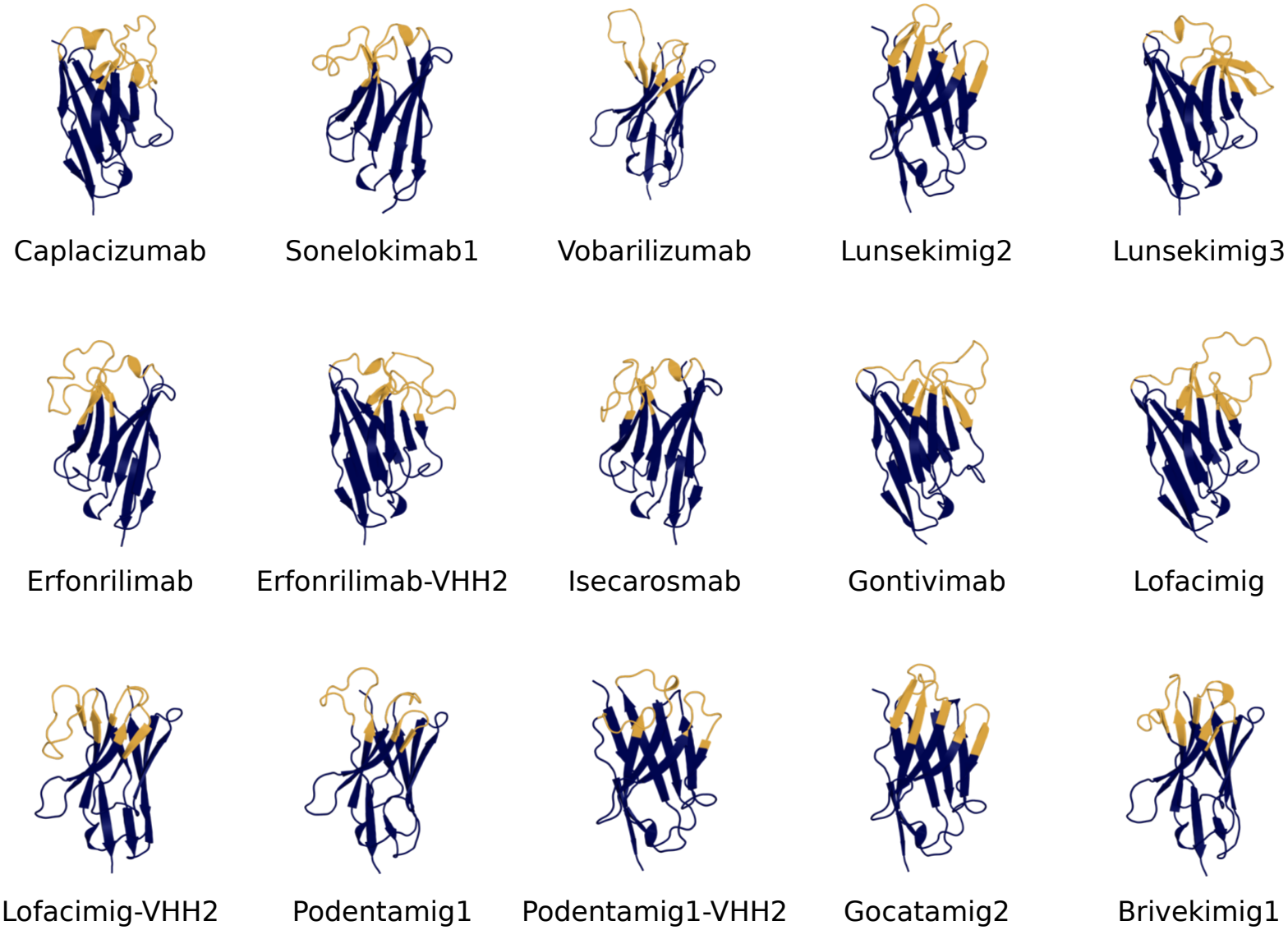
The 15 VHH frameworks. Each is the ColabFold structure of the parent VHH domain, with the framework in navy and the three CDR loops, which every method redesigned, in gold.

### GPU budget and selection

We allocated 192 H100 GPU-hours on Modal per method and target to generate and score designs. We selected 24 designs from each pool for experimental validation using the method’s selection procedure. In Figure 2A and Figure 3A, we outline Germinal runs in red when their effective GPU-hours, our estimate of the compute behind the selection pool, are below 75% of the budget (144 GPU-hours). This applies to 10 targets (Appendix C.2).

### Design methods

Table 1 summarizes generation and selection for the seven design methods. Below we specify the configuration used for each method.

### BindCraft2

We ran BindCraft2 [17] (BindCraft2 v1.0.4, commit `d502f19`) with its VHH preset defaults, with one exception: we set the design mask to the three CDR spans of the drawn framework, in place of the preset mask. Full settings are in Table C1.

#### Generation

AF2-Multimer [18] hallucination (ColabDesign) on the CDRs, ProteinMPNN [16] redesign and an AF2-Multimer refold, through the `bindcraft design` entrypoint. We applied two fixes to v1.0.4. The first counts held spans as part of the framework, which the scaffold-retention and framework-RMSD filters need to evaluate. The second applies the CDR mutations to the chain the scaffold file is actually read as, working around BindCraft2 issue 47, in which chain labels are read differently under biotite 2. Neither changes a threshold.

#### Input

Target as a structural template (shared crop). Binder single-sequence.

#### Selection

Nine accept gates on the AF2-Multimer refold of each redesigned sequence: ipTM ≥ 0.70, pTM ≥0.55, ipAE ≤ 0.35, binder pLDDT in the complex ≥0.70, unbound binder pLDDT ≥0.70, zero backbone clashes, ≥7 interface residues, off-paratope contact fraction ≤ 0.20 and 100% scaffold sequence identity. The ipAE is the mean predicted aligned error over all binder–target residue pairs, divided by 31 Å. We ranked the designs that passed by ipDAE, BindCraft2’s distance-masked interface confidence and broke ties by higher ipTM and then lower ipAE. Where fewer than 24 designs passed, we filled the panel from the refolded candidates that did not pass and had an ipDAE above zero, ranked by ipTM, highest first. The panel contains distinct sequences only.

### BoltzGen

We ran BoltzGen [6] (boltzgen 0.3.2, commit `31d9d9b`) with the defaults of its `nanobody-anything` protocol. Full settings are in Table C2.

#### Generation

All-atom diffusion of the CDR backbone on the fixed framework. BoltzGen’s inverse-folding model writes the CDR sequence and its Boltz-2 [25] cofold scores the result.

#### Input

Structure for both chains (the target crop and the framework fold), with no MSA.

#### Selection

Boltz-2 cofold, then BoltzGen’s `Filter` (a composite quality score with a sequence-diversity downselect) over the pooled designs.

### ESMFold2

We ran ESMFold2 [19] (esm 3.4.1.post1) with the cookbook defaults, with two exceptions: we turned the scaling-critic ensemble off, and we set antibody mode explicitly rather than relying on auto-detection. Full settings are in Table C3.

#### Generation

Gradient hallucination: 150 SGD steps on the binder logits through the ESMFold2 design models [20, 21], two inversion models alternating, with a pLM pseudo-perplexity term. The models use an ESMC-6B trunk.

#### Input

Sequence only. Both chains are single-sequence.

#### Selection

We scored every design with four ESMFold2 scoring models and ranked by their mean interface ipTM.

### Germinal

We ran Germinal [7] (commit 1e1c1a5) with its released VHH defaults, which cofold with Protenix-v1 (the Germinal paper cofolds with AlphaFold3, which we did not use because of its non-commercial license), with two exceptions. We removed the three filter terms that assume a specified epitope (two hotspot terms and the self-consistency RMSD). On 11 targets (FGF-1, PD-L1, IL7RA, CD33, Mesothelin, ST2, TrkA, LAG-3, ICAM-1, CSF1R and DLL4) we relaxed the hallucination confidence thresholds and the initial filters, because the defaults yielded no or very few designs in trial runs or were expected to, so that every completed trajectory was cofolded and scored. Full settings are in Table C4.

#### Generation

Two stages on the scaffold. AF2-Multimer [18] hallucination of the three CDRs with an IgLM [22] [`HUMAN`] naturalness term is followed by AbMPNN [23] inverse folding of the non-contact CDR residues. Germinal holds the framework with a soft sequence bias during hallucination (`bias_redesign`, at its default of 10), which does not prevent substitutions, and 61% of the selected designs differ from their drawn framework at one or more positions. AbMPNN keeps all framework positions fixed.

#### Input

Target structure seeds hallucination. At the Protenix-v1 [24] cofold we supplied the target as sequence with a target MSA, and the binder as single sequence.

#### Selection

Germinal’s acceptance is an 11-term pass/fail gate: Protenix confidence terms, pDockQ2 [36] (computed by the ipSAE [37] program) and PyRosetta [38] interface geometry. The top-24 panel is the 24 distinct designs with the highest Protenix-v1 ipTM (Germinal’s `external_iptm`). None of them passes this final acceptance filter on any target, with the default or the relaxed hallucination thresholds, so every Germinal panel is made up of designs outside it.

### mBER

We ran mBER [8] (mber-open, commit `5cc8e05`) with its released VHH defaults. Full settings are in Table C5.

#### Generation

Gradient hallucination on AF2-Multimer [18] (AfDesign binder), through mBER’s Template, Trajectory and Evaluation pipeline: schedule-free SGD with early stopping on ipTM, then scoring by an AF2-Multimer complex fold, a NanoBodyBuilder2 [39] monomer fold and AMBER relax. An ESM2-650M [21] pLM gives a per-position binder sequence prior.

#### Input

Target as a structure template (shared crop) with single sequence. Binder as a single-sequence masked prompt.

#### Selection

Accept gate of ipTM ≥ 0.75 and pLDDT ≥ 0.70, then ranking by ipTM for the top-24 panel.

### Promera-2

We ran Promera-2 with projected-gradient optimization on the probability simplex and a design objective of interface ipTM restricted to CDR–target pairs. Full settings are in Table C6.

#### Generation

Gradient hallucination over the Promera-2 trunk: backpropagation to the binder sequence logits, with the framework fixed and the three CDRs designed, optimizing CDR-ipTM. We designed in stages: an initial round of design, then three rounds of refinement. We carried a design into refinement when the four scoring checkpoints agreed on its binding footprint.

#### Input

Target primary sequence only. Binder single-sequence.

#### Selection

We scored every design with four held-out Promera-2 checkpoints, which come from three training runs, one of them sampled at two steps. We defined a design’s score as its mean CDR-ipTM over the four (`mean_cdr_iptm`). For each target we selected the 24 designs with the highest score.

### RFD4-Proteina

We ran RFD4-Proteina [10] (version 0.0.3, commit `bc004fe6`); full settings are in Table C7. We report here the following departures from the published VHH protocol:

#### Refolding model

The authors score designs with an AlphaFold3 refold. AlphaFold3’s weights are licensed for non-commercial use only, so we refolded with OpenFold3, as suggested by the official release.

#### Hotspots

The VHH recipe samples two or three target hotspots around an initially specified hotspot residue. Because this benchmark runs methods without specifying an epitope, we turned off the hotspot sampling stage. However, as RFD4-Proteina was trained almost entirely with hotspot sampling, this no-hotspot use case is likely out of distribution.

#### Self-consistency filter

The released pass criterion requires an interface PAE of at most 2.0 Å and a self-consistency RMSD (scRMSD) of at most 2.0 Å, measured on the binder between the design and its refold after aligning on the target. In our hands, OpenFold3 usually docked the VHH far from its designed position, with a median scRMSD of 45.9 Å among designs within the interface PAE gate. Only 6 of those 3,525 designs across the 17 benchmark targets would pass both terms, leaving too few to fill any panel. We therefore dropped the scRMSD term and gated on interface PAE alone.

#### Refinement

The published VHH protocol did not contain details on how to select candidates for expansion, nor how to balance compute between initial design and refinement stages within a fixed compute budget. As such, we initially ran only the first pool-generation step. However, the refinement being a crucial step in improving the quality of designed pools, the eventual pool is likely significantly worse than what would be achieved following the clustering and refinement steps of the published protocol within the defined budget.

#### Generation

All-atom flow-matching diffusion, structure-conditioned, building on Proteina [26] and RFdiffusion [27]. On the fixed framework it diffuses the CDR backbone and sequence together, with the VHH recipe (`antibody_design`).

#### Input

Generation was structure-conditioned on the target crop (chain A) and the framework fold (chain H). We scored designs with an OpenFold3 [28] cofold, given the target sequence with the crop as a template and the binder as single sequence.

#### Selection

A gate of OpenFold3 (OF3) interface PAE ≤ 2.0 Å, then ranking by OF3 interface PAE ascending for the top-24 panel. The panel contains distinct sequences only. Where fewer than 24 designs passed, we filled the panel with the next distinct designs by interface PAE.

### Mol-1 scoring

We cofolded each selected design with its target using Mol-1 [29], with one seed, 5 diffusion samples, 20 recycles and 200 diffusion steps per design. We gave Mol-1 the target sequence with its ColabFold MSA [34] and the binder as a single sequence, and we used no templates. We define a design’s Mol-1 ipTM and ipSAE [37] as the mean over its five samples, and we call a design high-ipTM when its Mol-1 ipTM is at least 0.7.

### Sequence features, interfaces and diversity

#### Sequence features

We split each design into framework regions and CDRs with the framework templates described under Frameworks. Where a method changed framework residues, we split it by sequence anchors that reproduce the template boundaries and assigned it to the framework with the fewest differences. Composition features are fractions of the residues of CDR1–3 together. We computed the net side-chain charge, mean hydropathy and ESM-C pseudo-perplexity of the CDRs as in Figure 5E. As a natural reference we took the 1,109 distinct camelid VHH sequences in SAbDab with all three IMGT CDRs [31, 32], the CDR convention of our framework templates.

#### Framework changes

We compared each design position by position with the framework it was drawn from, as recorded in its method’s run records. BoltzGen does not record the framework, nor do 1,320 BindCraft2 pool designs; for these we took the template of the same length with the fewest framework differences. Templates keep their CDR lengths, and no design differs from its template in length, so the framework positions of a design are those of its template, which we numbered in IMGT.

#### Interfaces

From the 5 Mol-1 samples of each selected design we took the residues of each chain with a heavy atom within 5 Å of the other chain in at least 3 samples. The target residues form the footprint, as in Figure 5; the binder residues give the share of the interface in each CDR and in the framework. The contact counts, buried surface area and approach angle of Figure 5G use one Mol-1 cofold per design and 896 SAbDab complexes, as defined in its caption.

#### Diversity

The identity of two designs is the number of identical aligned positions in a global alignment of their concatenated CDRs, divided by the length of the longer. The sequence Vendi score [30] of a set is the exponential of the Shannon entropy of the eigenvalues of its identity matrix divided by the set size. For the pools we averaged the Vendi score over 10 random draws of 24 designs. Epitopes use the footprints of high-ipTM designs (mean Mol-1 ipTM at least 0.7), except that Figure 5C and D include every binder. For epitope Vendi, we compared two footprints by dividing the size of their intersection by the size of the smaller footprint. To compare binders with their panel, we drew the same number of high-ipTM designs from the panel 50 times and averaged the epitope Vendi score of the draws.

### Experimental validation

#### VHH expression

We sent the selected designs to GenScript to be produced as His-tagged VHHs by *E. coli* cell-free expression, each with an N-terminal methionine and a C-terminal His_6_ tag. Antigens are the vendor constructs in Table 2.

#### Binding assay

GenScript measured binding by SPR (Carterra LSA). For each target, the designs selected for it (24 per method) were captured on an anti-His sensor array, alongside 48 reference regions with no design. The antigen was injected over the array at a single concentration of 1,000 nM in HBSTE running buffer, and we subtracted the reference signal from the signal at each design’s spot.

#### Binder calls

We fitted each sensorgram independently with a 1:1 Langmuir binding model, which has one association rate *k*_*a*_ and one dissociation rate *k*_*d*_, at the single antigen concentration *C* = 1,000 nM. For each target we set a fixed 100%-active saturation response *R*_max_ = 123.57 RU ×*M*_antigen_*/*15 kDa. The first factor is the mean VHH capture across all 2,853 assayed designs on the 17 benchmark targets, including those of RFD4-Proteina. The nominal VHH mass is 15 kDa, and *M*_antigen_ is the sequence-calculated mass of the assayed antigen polypeptide. We divided the endpoint response at the end of antigen injection by *R*_max_. We called a design a binder if the response fraction was at least 0.10 and its fitted apparent *K*_*D*_ was at or below 100 µM. This excludes the cluster of very weak apparent affinities in Figure 3E, which are likely bulk shift artifacts. We bounded the association rate to 10^2^–10^8^ M^*−*1^ s^*−*1^ and the dissociation rate to 10^*−*5^–1 s^*−*1^. We used the same rule for fits with a rate at one of these bounds; 3 binders have one. Binders with a response fraction of at least 0.25 are high confidence. Table 4 gives the equivalent RU cutoffs.

**Table 4.** Response cutoffs for the binder call. The binder and high-confidence cutoffs are 10% and 25% of the fixed target saturation response, respectively. Binders also have an apparent *K*_*D*_ at or below 100 µM.

|  | Antigen | Binder | High-confidence | Binders |  |
| Target | mass (kDa) | cutoff (RU) | cutoff (RU) | below high | high-confidence |
|---|---|---|---|---|---|
| TGF-α | 5.55 | 4.6 | 11.4 | 0 | 1 |
| IGF-1 | 7.79 | 6.4 | 16.0 | 8 | 19 |
| IL-13 | 12.34 | 10.2 | 25.4 | 1 | 2 |
| GM-CSF | 14.48 | 11.9 | 29.8 | 0 | 2 |
| FGF-1 | 15.97 | 13.2 | 32.9 | 8 | 8 |
| IL-20 | 17.66 | 14.5 | 36.4 | 2 | 6 |
| IL-1β | 17.51 | 14.4 | 36.1 | 1 | 1 |
| IL-18 | 18.22 | 15.0 | 37.5 | 11 | 9 |
| IFN-α2 | 19.27 | 15.9 | 39.7 | 5 | 11 |
| IL7RA | 25.26 | 20.8 | 52.0 | 4 | 2 |
| PD-L1 | 25.19 | 20.8 | 51.9 | 10 | 12 |
| CD33 | 27.33 | 22.5 | 56.3 | 1 | 1 |
| Mesothelin | 32.39 | 26.7 | 66.7 | 1 | 5 |
| TrkA | 40.71 | 33.5 | 83.8 | 0 | 1 |
| LAG-3 | 45.30 | 37.3 | 93.3 | 16 | 15 |
| CSF1R | 54.50 | 44.9 | 112.2 | 6 | 1 |
| DLL4 | 54.88 | 45.2 | 113.0 | 2 | 6 |

## A Additional experimental results

### A.1 SPR responses and sensorgrams

#### VHH capture

Median capture is 105 RU (interquartile range 61–172 RU). High-confidence binders, mid-confidence binders and non-binders have median captures of 195, 145 and 100 RU, respectively. Because the response cutoffs are fixed for each target, lower capture makes a design less likely to reach the binder cutoff (Figures A1 and A2).

**Figure A1.**
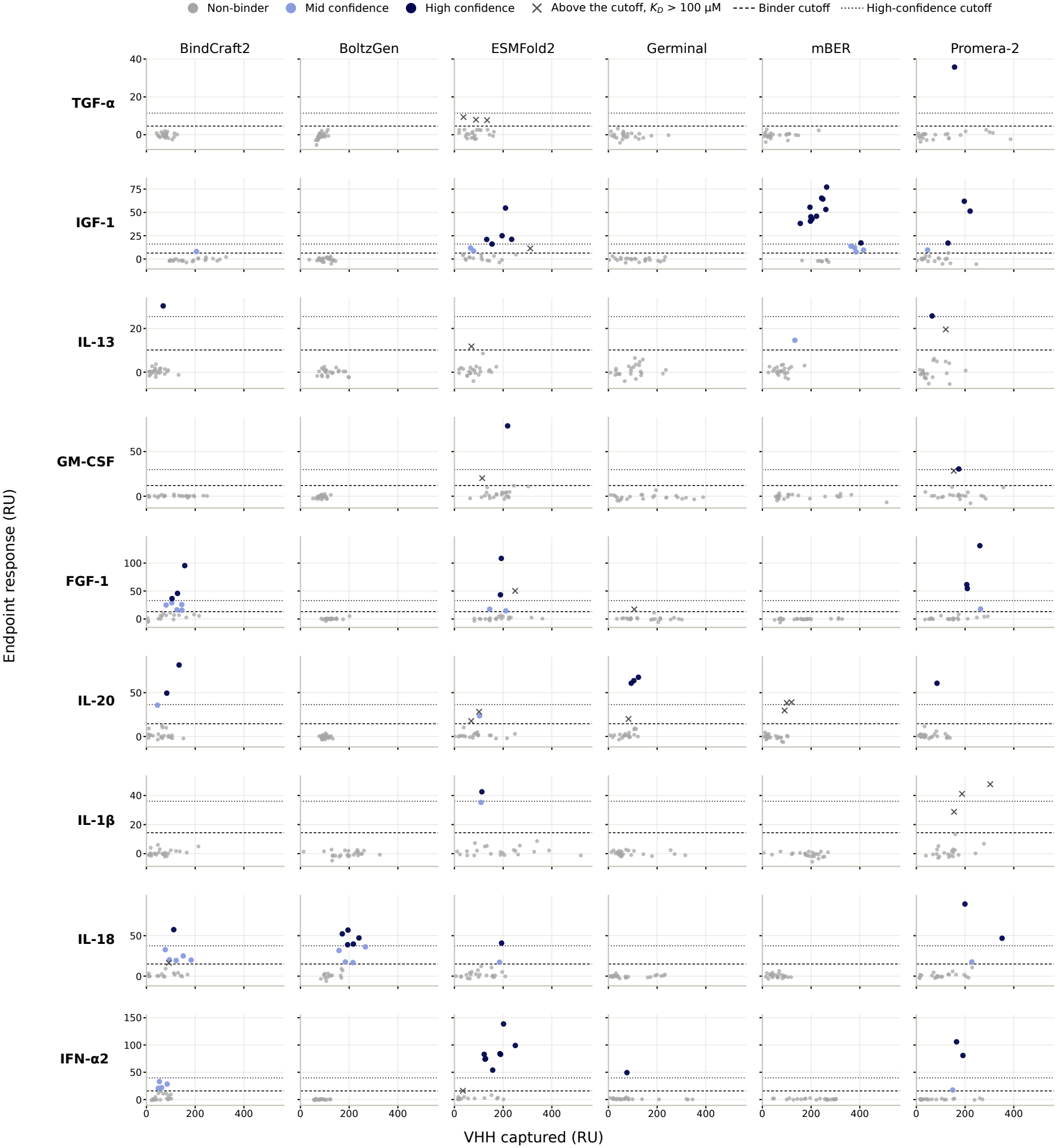
Endpoint response against VHH captured, by antigen and method. Each point is a tested design measured at 1 µM antigen. Crosses reach the binder floor and have a fitted apparent *K*_*D*_ above 100 µM (Methods).

**Figure A2.**
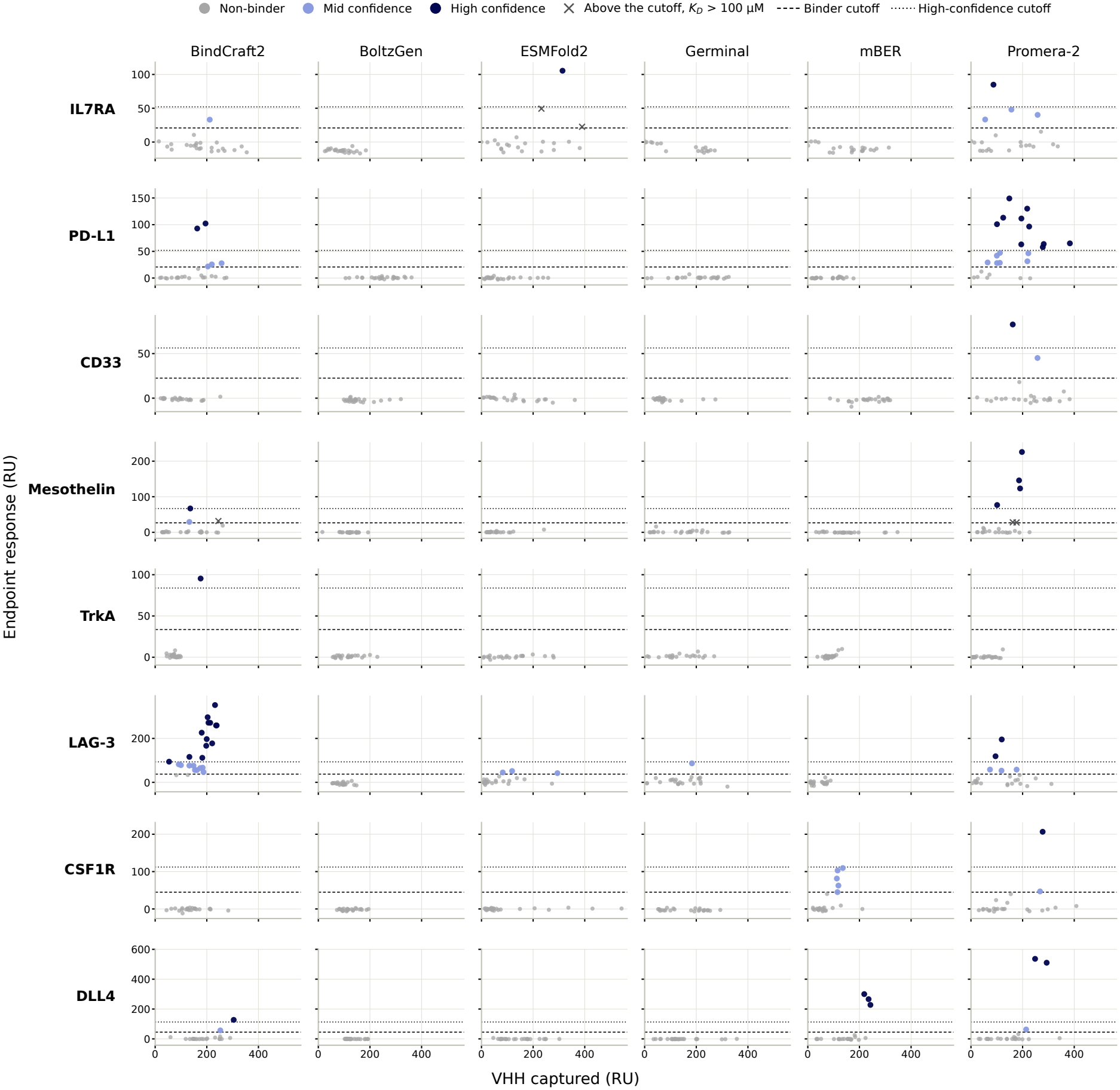
Endpoint response against VHH captured, by antigen and method (continued). Each point is a tested design measured at 1 µM antigen. Crosses reach the binder floor and have a fitted apparent *K*_*D*_ above 100 µM (Methods).

**Figure A3.**
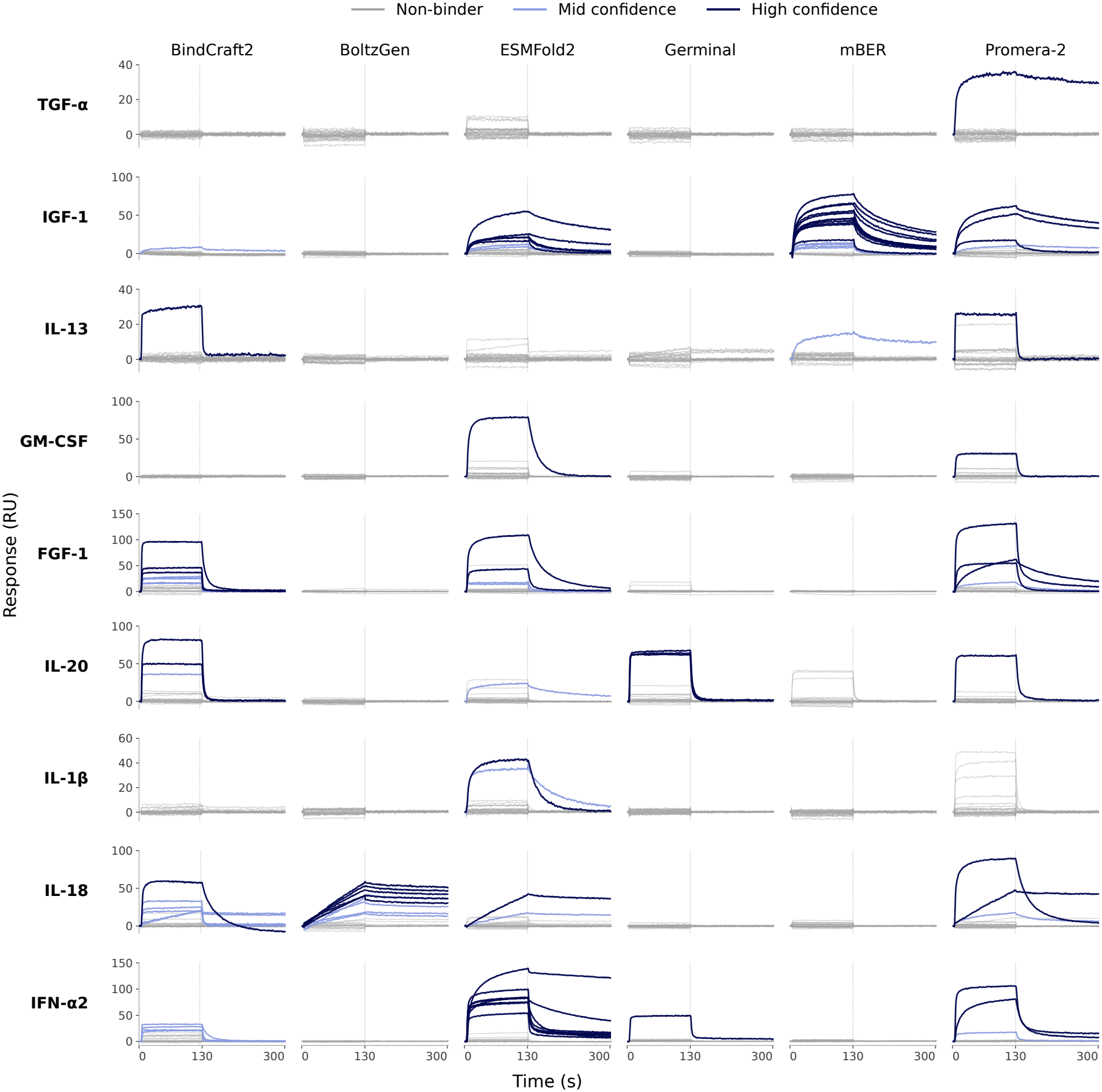
SPR sensorgrams by antigen and method. Each curve is one tested design measured at 1 µM antigen. The binder and high-confidence response floors are 10% and 25% of saturation. Binders also have a fitted apparent *K*_*D*_ at or below 100 µM. Dotted lines mark the start of dissociation.

**Figure A4.**
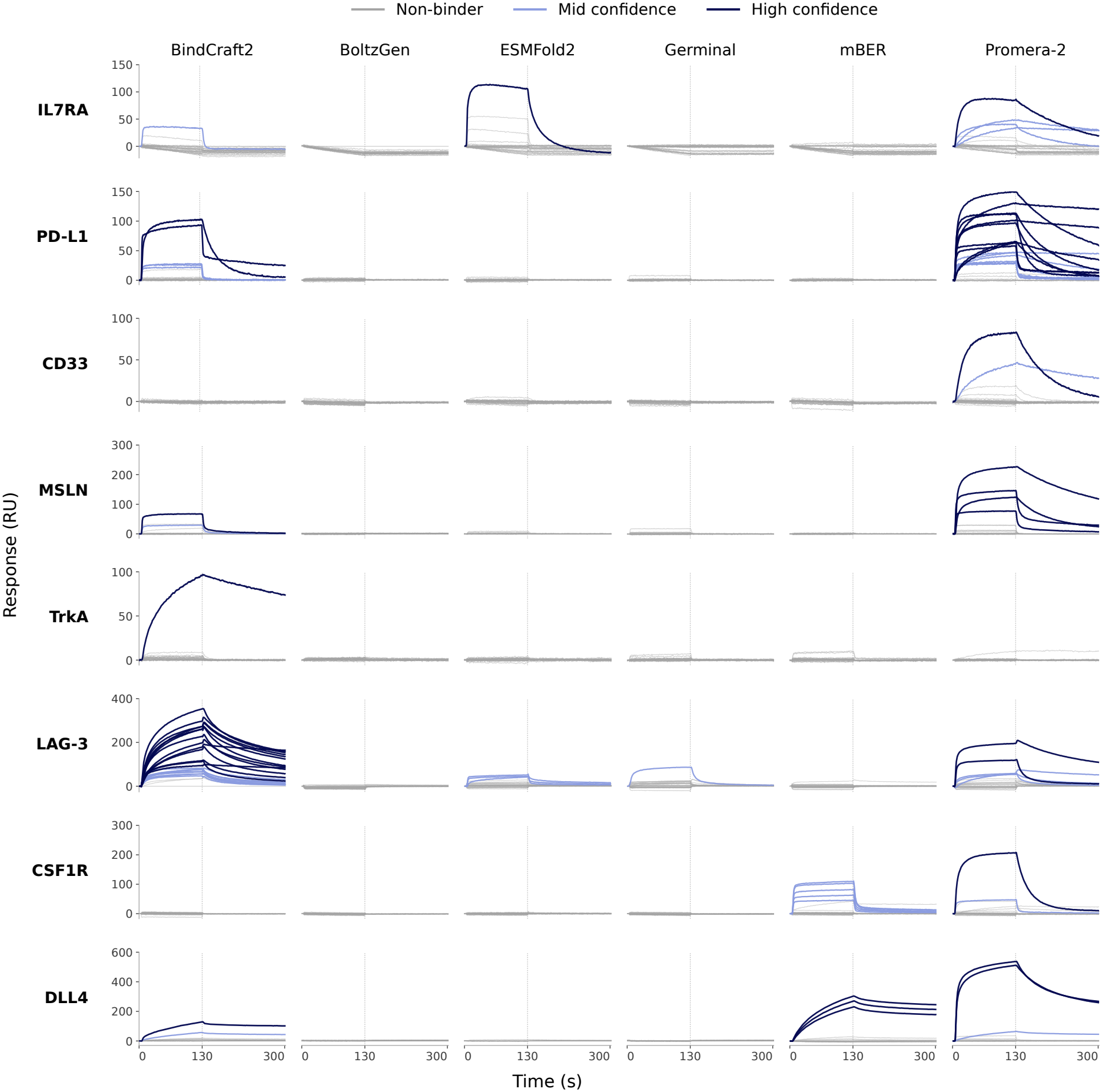
SPR sensorgrams by antigen and method (continued). Each curve is one tested design measured at 1 µM antigen. The binder and high-confidence response floors are 10% and 25% of saturation. Binders also have a fitted apparent *K*_*D*_ at or below 100 µM. Dotted lines mark the start of dissociation.

### A.2 Binding and affinity analysis

In this section, we examine how the choice of which designs to count and the SPR response cutoff affect binding rates. We also summarize the apparent affinities of the binders.

#### Designs counted

When too few designs cleared a method’s gate, we filled the SPR panel by ranking the remaining designs by scores such as ipTM. Figure 3 includes all of those designs. To see how much this backfill affected the success rates, we also report rates restricted to designs that met each method’s gate where possible (Table A1 and Figure A5). For BindCraft2, we count the gate-passing designs selected by ipDAE and the ipTM-ranked panels on targets where no design passed. None of the tested Germinal designs passes its full 11-term acceptance gate, so we count those with Protenix-v1 ipTM above 0.74, one term of that gate. For the other methods we count all tested designs.

**Table A1.** SPR binders by method. The target denominator includes targets with at least one design in the corresponding set.

|  | **Counted, 17 targets** |  | **All tested, 17 targets** |  |
| **Method** | binders | targets | binders | targets |
|---|---|---|---|---|
| Promera-2 | 55/408 (13.5%) | 15/17 | 55/408 (13.5%) | 15/17 |
| ESMFold2 | 29/408 (7.1%) | 9/17 | 29/408 (7.1%) | 9/17 |
| BindCraft2 | 56/405 (13.8%) | 12/17 | 56/405 (13.8%) | 12/17 |
| Germinal | 5/152 (3.3%) | 3/14 | 5/408 (1.2%) | 3/17 |
| mBER | 24/408 (5.9%) | 4/17 | 24/408 (5.9%) | 4/17 |
| BoltzGen | 9/408 (2.2%) | 1/17 | 9/408 (2.2%) | 1/17 |

**Figure A5.**
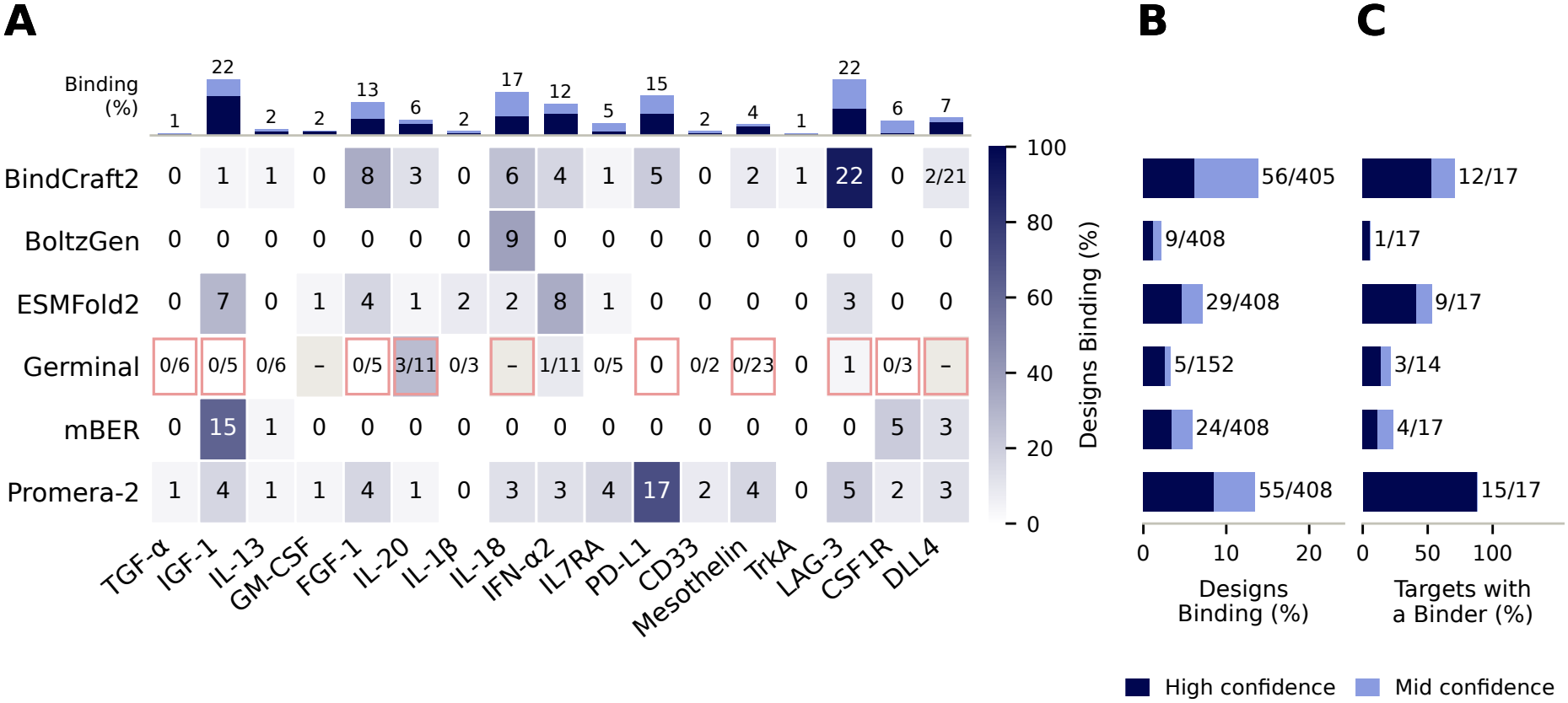
SPR binders in the counted subsets. Counts and rates use the subsets defined in Appendix A.2. **(A)** Binder counts by method and target. A cell shows binders over designs counted when the denominator differs from 24. A dash marks a cell with no counted design. Red outlines mark Germinal runs with effective GPU-hours below 75% of budget (Appendix C.2). **(B, C)** Sample and target success rates by method, respectively, with methods in the row order of A.

**Figure A6.**
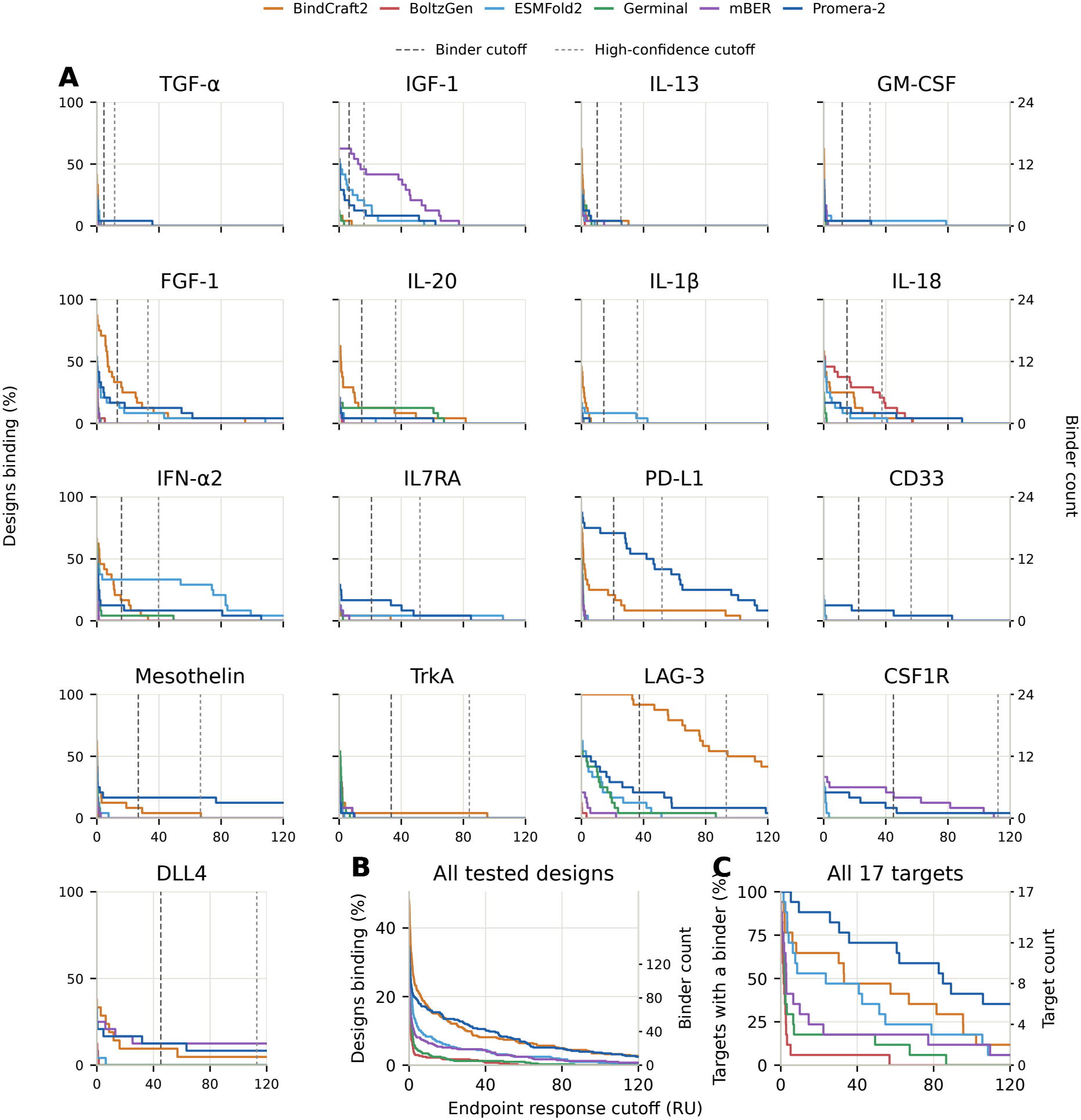
SPR binding rates across endpoint-response cutoffs. **(A)** Sample success rates within each method and target. Dashed lines mark each target’s binder and high-confidence cutoffs. **(B, C)** Overall sample and target success rates by method. At each cutoff, a design counts as a binder if its endpoint response meets the cutoff and its apparent *K*_*D*_ is at or below 100 µM. B and C apply each RU cutoff uniformly across targets, whereas the binder call uses mass-scaled cutoffs. The right axes in A and B use 24 and 408 tested designs as reference totals, respectively. BindCraft2 has 21 tested designs on DLL4 and 405 in total.

**Table A2.** Apparent affinities of the binders by method. Binders on the 17 benchmark targets. *K*_*D*_ = *k*_*d*_*/k*_*a*_ is from our 1:1 fit of each sensorgram at one antigen concentration. Values are given as the median with the first and third quartiles over the binders; values at or above 1,000 nM, the antigen concentration, have limited resolution, so a median above 1,000 nM means that at least half of a method’s binders have an apparent *K*_*D*_ in that range. Response is the median endpoint response.

| Method | Binders | Apparent *K<sub>D</sub>* (nM) | *K<sub>D</sub>* < 100 nM | Response (RU) |
|---|---|---|---|---|
| BindCraft2 | 56 | 370 [174–1,534] | 8 | 56 |
| BoltzGen | 9 | 215 [129–447] | 1 | 39 |
| ESMFold2 | 29 | 264 [126–622] | 6 | 43 |
| Germinal | 5 | 3,259 [3,026–3,658] | 0 | 64 |
| mBER | 24 | 245 [125–1,816] | 3 | 50 |
| Promera-2 | 55 | 221 [103–578] | 13 | 61 |

### A.3 In silico predictors of binding

In this section, we ask how well Mol-1 scores rank binders within a target compared with each method’s own score, and whether combining descriptors improves ranking on held-out targets.

**Figure A7.**
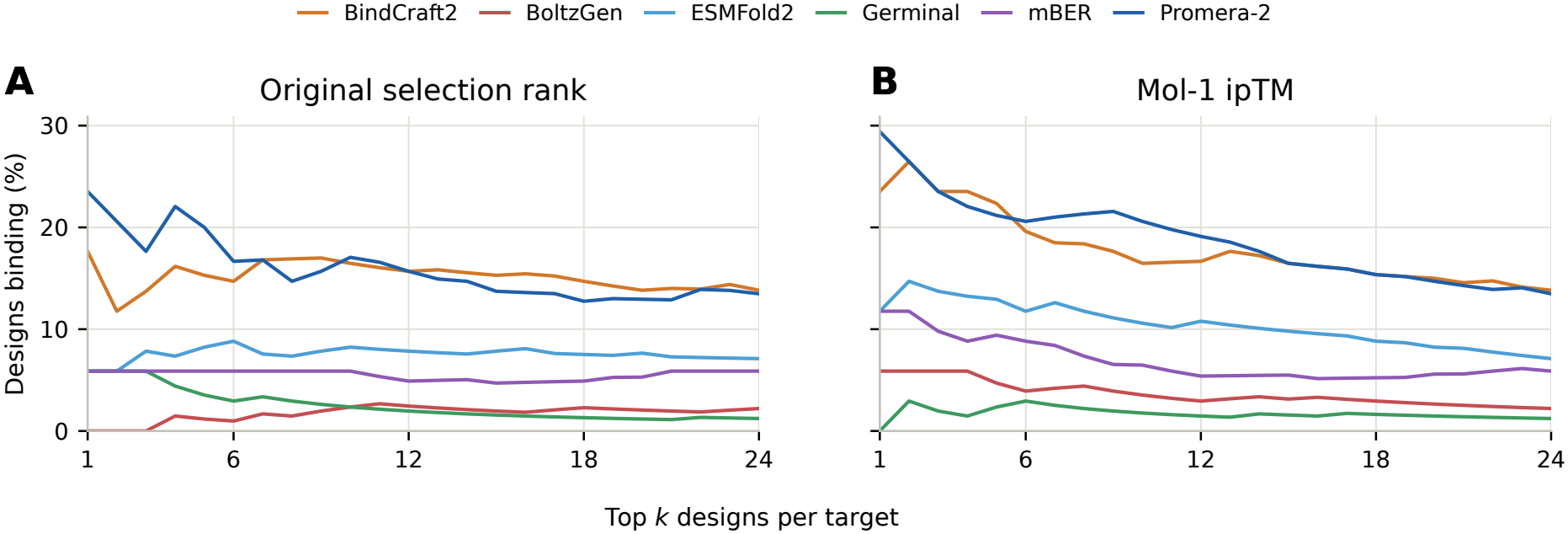
Binding among the top-ranked tested designs. For each method, we take up to *k* designs per target and report the percent that bind across the 17 benchmark targets. **(A)** Designs ranked by their original selection order, which uses mean CDR ipTM for Promera-2, the composite filter for BoltzGen and, for BindCraft2, ipDAE within its gates and ipTM elsewhere, highest first. **(B)** The same tested designs ranked by Mol-1 ipTM within each method and target.

#### In silico metrics against binding

Mol-1 ipTM ranks binders better than the method’s own score for 5 of the 6 methods (Figure A8A). Among binders, Mol-1 ipTM tracks affinity only weakly (Spearman *ρ* = −0.16 over the 175 binders with a resolved *K*_*D*_, Figure A8B).

#### Binding descriptors

Mol-1 ipTM alone gave the highest median average precision (AP) for ranking binders within targets, at 0.26 (interquartile range 0.15–0.39 across targets). Mol-1 ipSAE reached 0.27 (0.15–0.39; Figure A8C).

To test whether the descriptors carry complementary information, we fit an elastic-net logistic regression on 5 Mol-1 scores. We train on the designs of all targets but one and score the designs of the held-out target, for each target in turn. The combined model has a higher AP than ipTM on 9 of the 17 targets, but its median AP of 0.27 (0.12–0.38) is below that of ipTM alone (0.26).

#### Target features

To investigate if differences in success rates across targets can be explained by obvious structural features, we pooled the tested designs across methods for each target and calculated Pearson correlations between the resulting binding rates and target features (Figure A8D). P-SEA assigns helix, strand and coil fractions in the AF2 design crop. Surface hydrophobicity is mean exposed-residue Kyte–Doolittle hydropathy. Globularity is the negative size-normalized radius of gyration. Surface hydrophobicity and globularity are computed on the target chain of Mol-1 cofolds, averaged over 12 cofolds per target. Surface charge density is net charge of exposed Lys, Arg, Asp and Glu per unit solvent-accessible area in the AF2 crop. AF2 pLDDT is averaged over the design crop. N-glycosylation is the percentage of construct residues annotated as N-glycosylation sites in UniProt. None of the target features showed a statistically significant correlation with binding rate (*p* ≥ 0.05 in all unadjusted tests). The estimated correlation was positive for mean Mol-1 ipTM and negative for N-glycosylation. Surface charge density had the largest correlation in magnitude.

**Figure A8.**
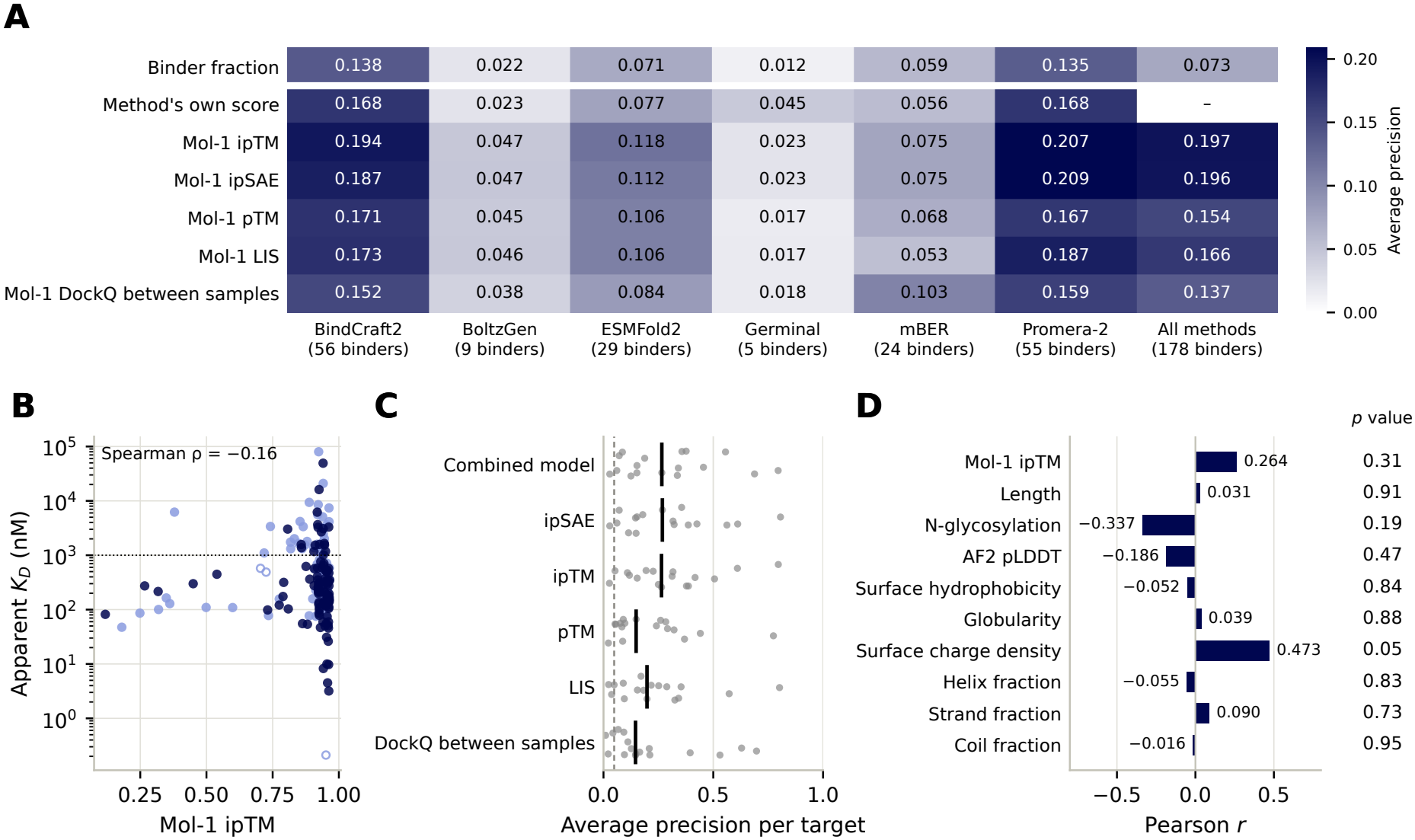
In silico predictors of binding. Tested designs on the 17 benchmark targets. **(A)** Average precision with designs ranked within each method’s panel for a target, or within each target in the all-methods column. The top row gives the binder fraction, which is the average precision of a random ranking. Mol-1 scores are means over five samples. **(B)** Mol-1 ipTM versus apparent affinity for binders, from our 1:1 fits. Navy and light blue mark high- and mid-confidence binders, and open points mark fits at a parameter bound, whose *K*_*D*_ is not resolved. The correlation uses resolved apparent affinities. The dotted line marks the antigen concentration. **(C)** Average precision of each Mol-1 descriptor and the combined elastic-net model for ranking binders within a target, with methods pooled. Each point is a target and bars show medians. The dashed line marks the median binder fraction across targets. The model is scored on held-out targets. **(D)** Pearson *r* between target features and binding rates, with designs pooled across methods within each benchmark target. The *p* values are two-sided and unadjusted.

### A.4 Predicted binder structures

**Figure A9.**
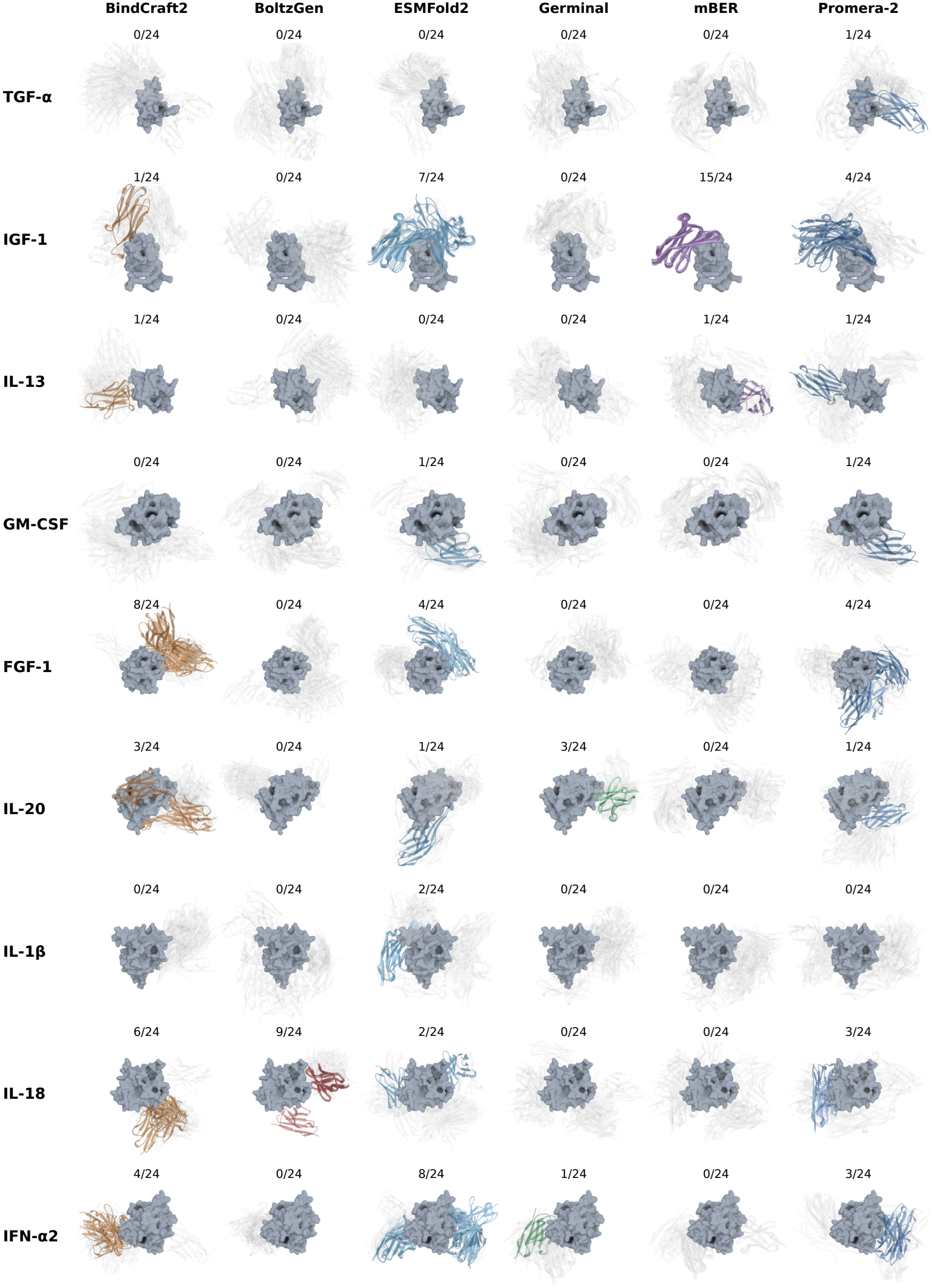
Mol-1 predicted structures of binders. One Mol-1 prediction per tested design, aligned on the antigen chain. Color marks SPR binders. Counts give binders over tested designs.

**Figure A10.**
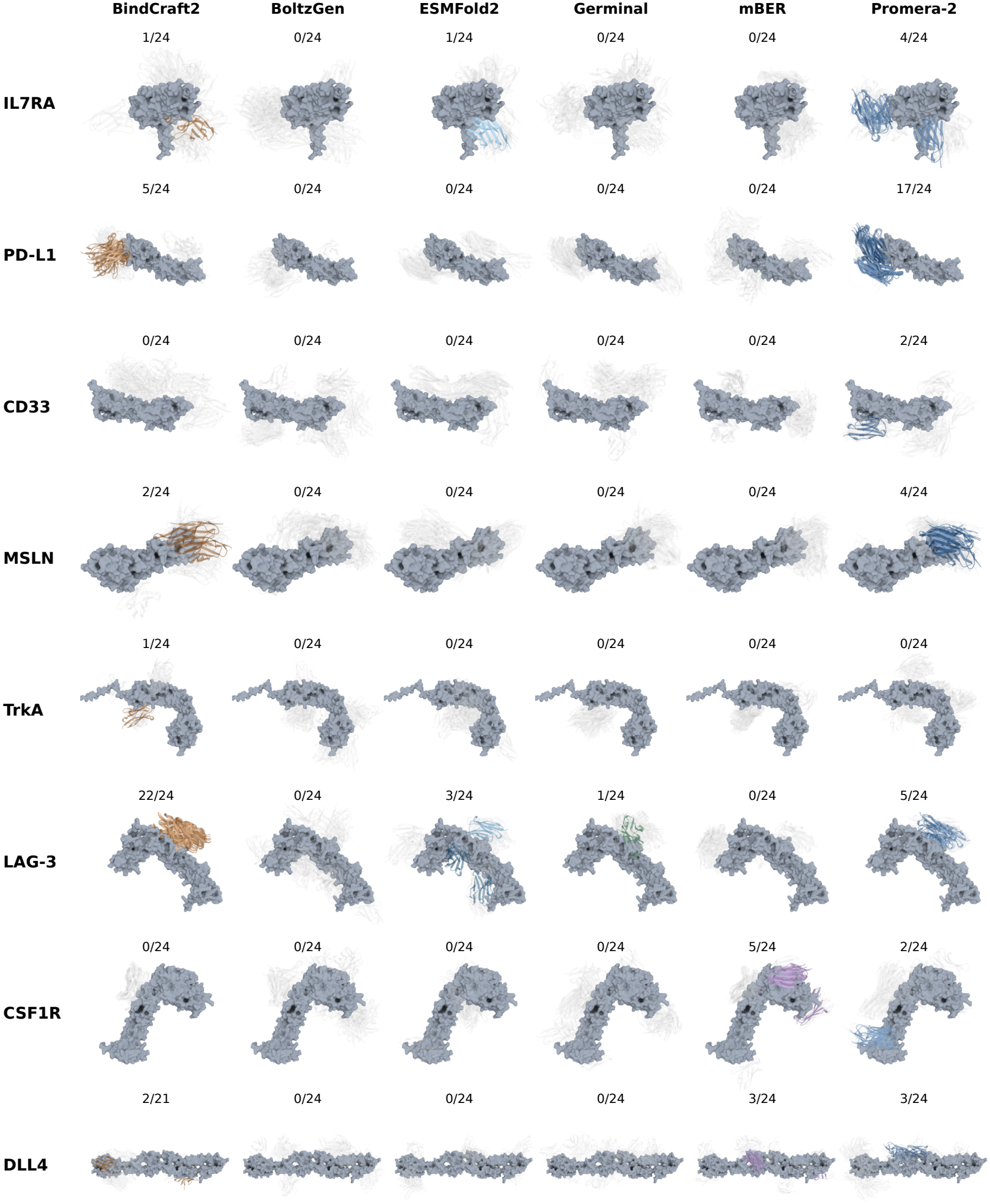
Mol-1 predicted structures of binders (continued). One Mol-1 prediction per tested design, aligned on the antigen chain. Color marks SPR binders. Counts give binders over tested designs.

### A.5 Binding by framework

We test the association between framework and binding by shuffling framework labels among the tested designs within each method and target (Figure A11). Binding is associated with framework beyond what method and target explain (permutation test, *p* < 0.001). The 178 binders fall in 39 of the 89 tested pairs of method and framework, and only 14 pairs have five or more binders. The sparse counts and the use of method-selected designs limit the analysis to an overall association.

**Figure A11.**
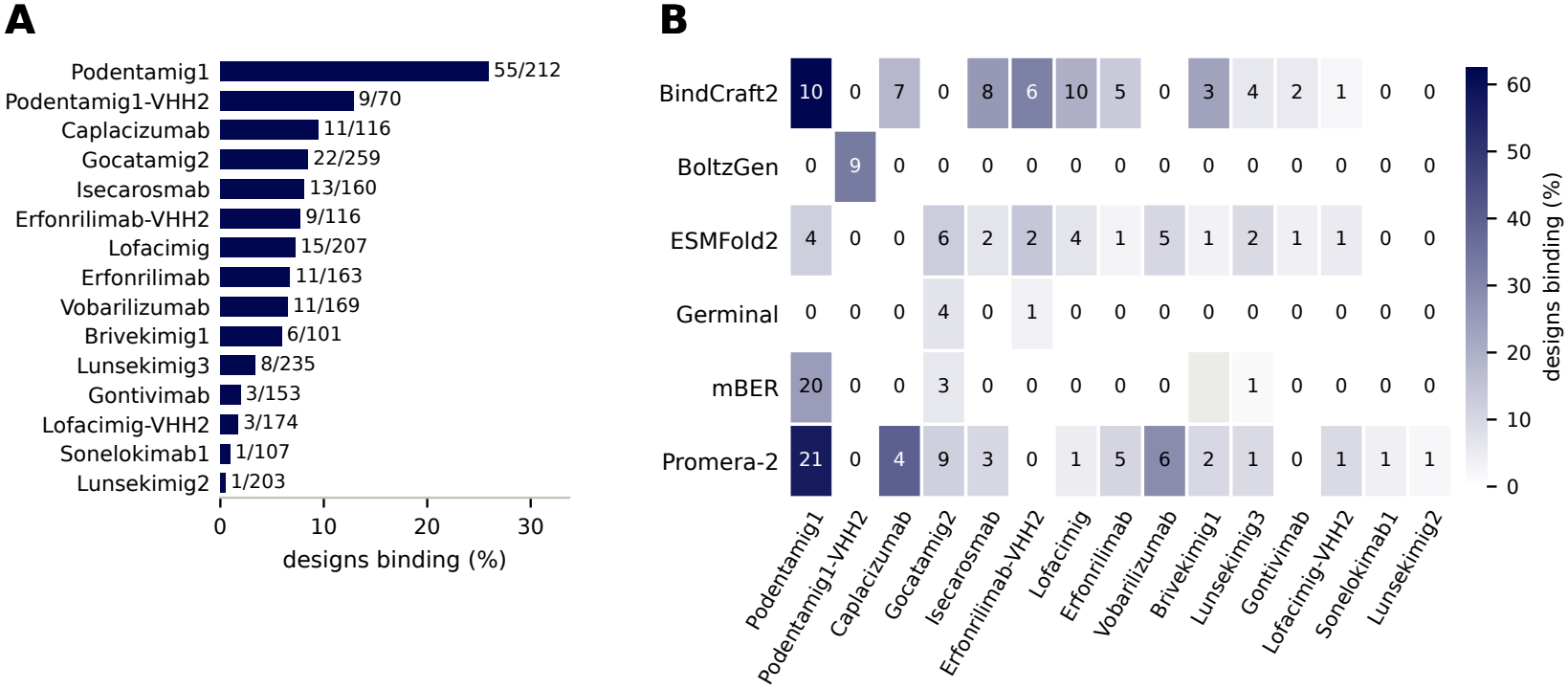
SPR binding by framework. **(A)** Binding rates and binder counts over designs tested. **(B)** Binder counts by method and framework. Gray cells have no tested designs.

### A.6 Cross-vendor repeat on PD-L1

We selected two targets, PD-L1 and IL-6, for validation at a second vendor, Sino Biological. As at GenScript, IL-6 bound the sensor surface nonspecifically, so we excluded it. The PD-L1 comparison covers 120 designs from five methods. Sino used a Carterra LSA with anti-His capture and 500 nM PD-L1. We fit the numerical Sino sensorgrams with the same 1:1 model using the recorded injection times and took the endpoint response at the last sample before dissociation. With the apparent *K*_*D*_ ceiling fixed at 100 µM, a response cutoff of 3.3 RU gave the closest agreement with GenScript on these designs. The vendors agreed on 114 of 120 calls. Both called 14 designs binders, with 3 called by GenScript alone and 3 by Sino alone (Jaccard similarity 0.70).

**Figure A12.**
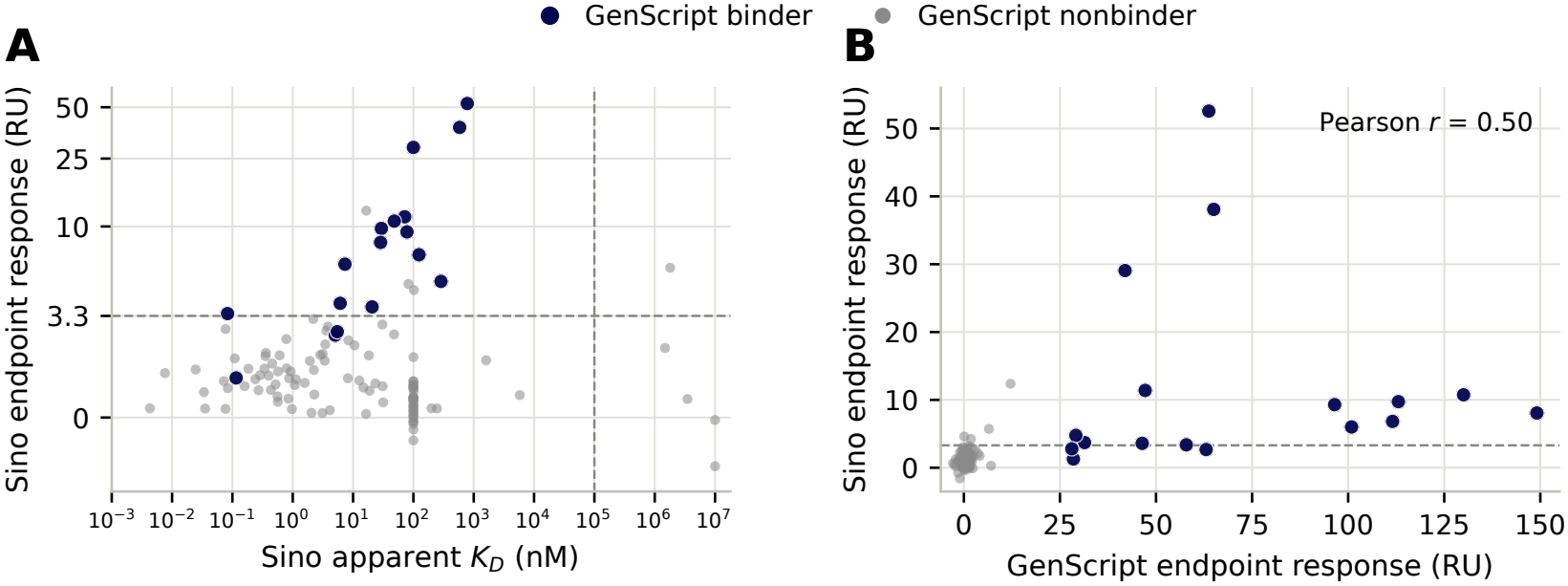
Cross-vendor comparison on PD-L1. **(A)** Sino endpoint response versus fitted apparent affinity. The vertical line marks the 100 µM ceiling. The response axis is linear near zero and logarithmic above. **(B)** Paired endpoint responses. Horizontal lines mark the 3.3 RU Sino cutoff.

## B Additional in silico results

### B.1 Framework usage

In this section, we ask how often methods changed residues in their starting frameworks and how panel selection changed the mix of frameworks for individual targets.

**Figure B1.**
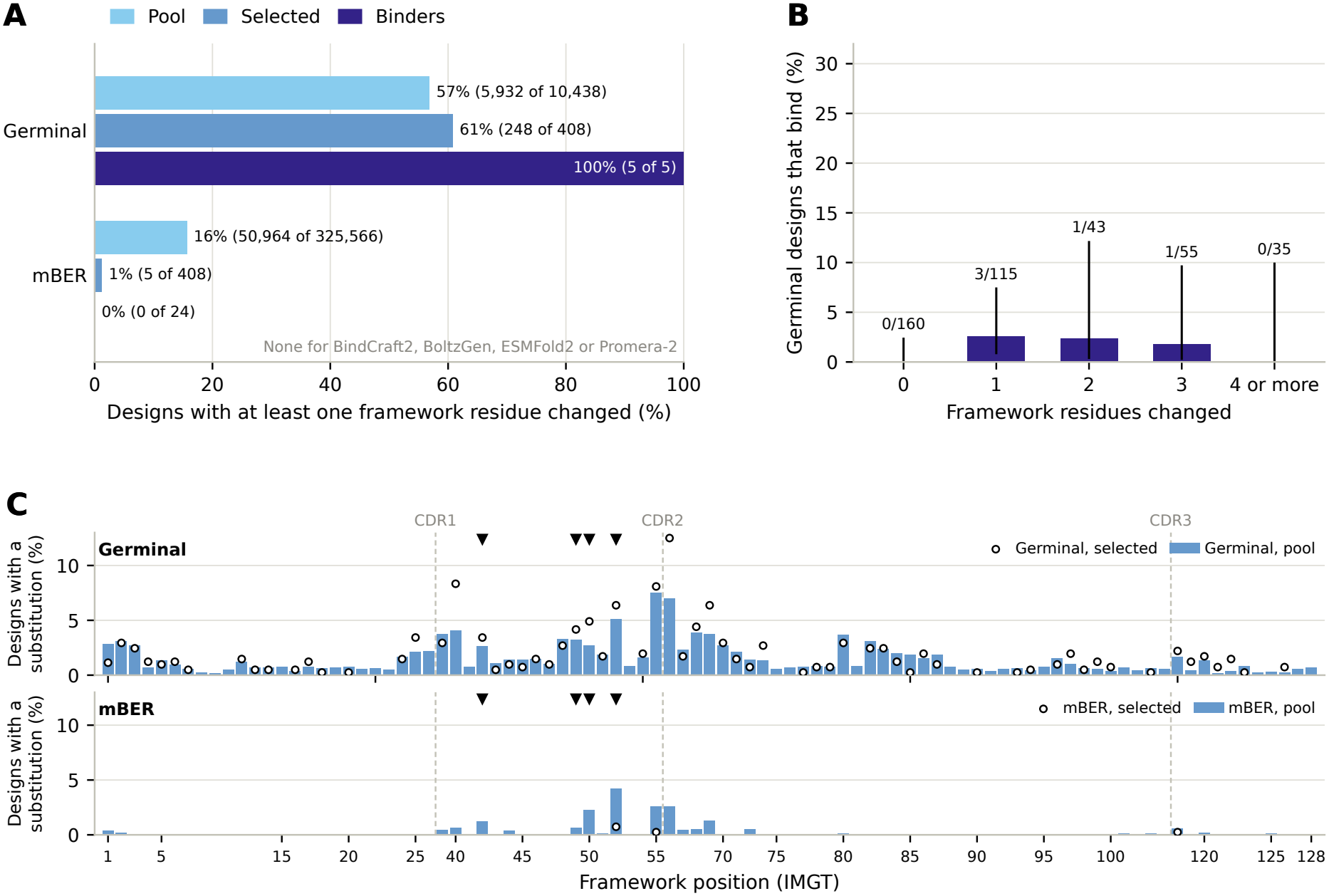
Framework changes, by method. **(A)** Frequency of framework changes in the deduplicated pools, selected designs and binders on the 17 benchmark targets. **(B)** Germinal binding rates by number of framework changes. Lines show 95% Wilson intervals and counts give binders over tested designs. **(C)** Substitution frequencies by IMGT position in the pools and selected panels. Triangles mark VHH hallmark positions.

#### Framework changes

Germinal and mBER were the only methods with framework substitutions in their recorded pools. We identified substitutions by comparing each design with its starting framework (Methods). Substitutions were present in 57% of Germinal’s pool and 61% of its selected designs. For mBER, they were present in 16% of the pool and 5 of the 408 selected designs. None of those 5 designs bound (Figure B1A).

Germinal’s three most frequently changed framework positions fall within the CDRs under Kabat. These are IMGT positions 66, 40 and 55 (12%, 8% and 8% of selected designs, respectively). Among tested Germinal designs with substitutions, 27% changed a VHH hallmark position (IMGT 42, 49, 50 or 52) and 59% changed a residue that contacted the target in the Mol-1 cofold.

#### Binding among Germinal designs

In the primary SPR panels, 5 of 248 designs with framework substitutions bound (2.0%), and 0 of 160 designs with unchanged frameworks bound (Figure B1B). A two-sided Fisher’s exact test gave *p* = 0.16. Median Mol-1 ipTM was 0.77 with substitutions and 0.67 with unchanged frameworks. Of the 5 binders, 4 had a substitution at IMGT position 55 and 3 shared their exact set of substitutions with another binder on the same target. The few binders and their shared changes limit what this comparison can tell us about whether substitutions improve binding.

#### Framework usage by target

Selection sometimes concentrated a panel on a single framework. For IGF-1, Podentamig1 made up fewer than one in ten designs in mBER’s pool and all 24 designs in its selected panel (Figure B2).

**Figure B2.**
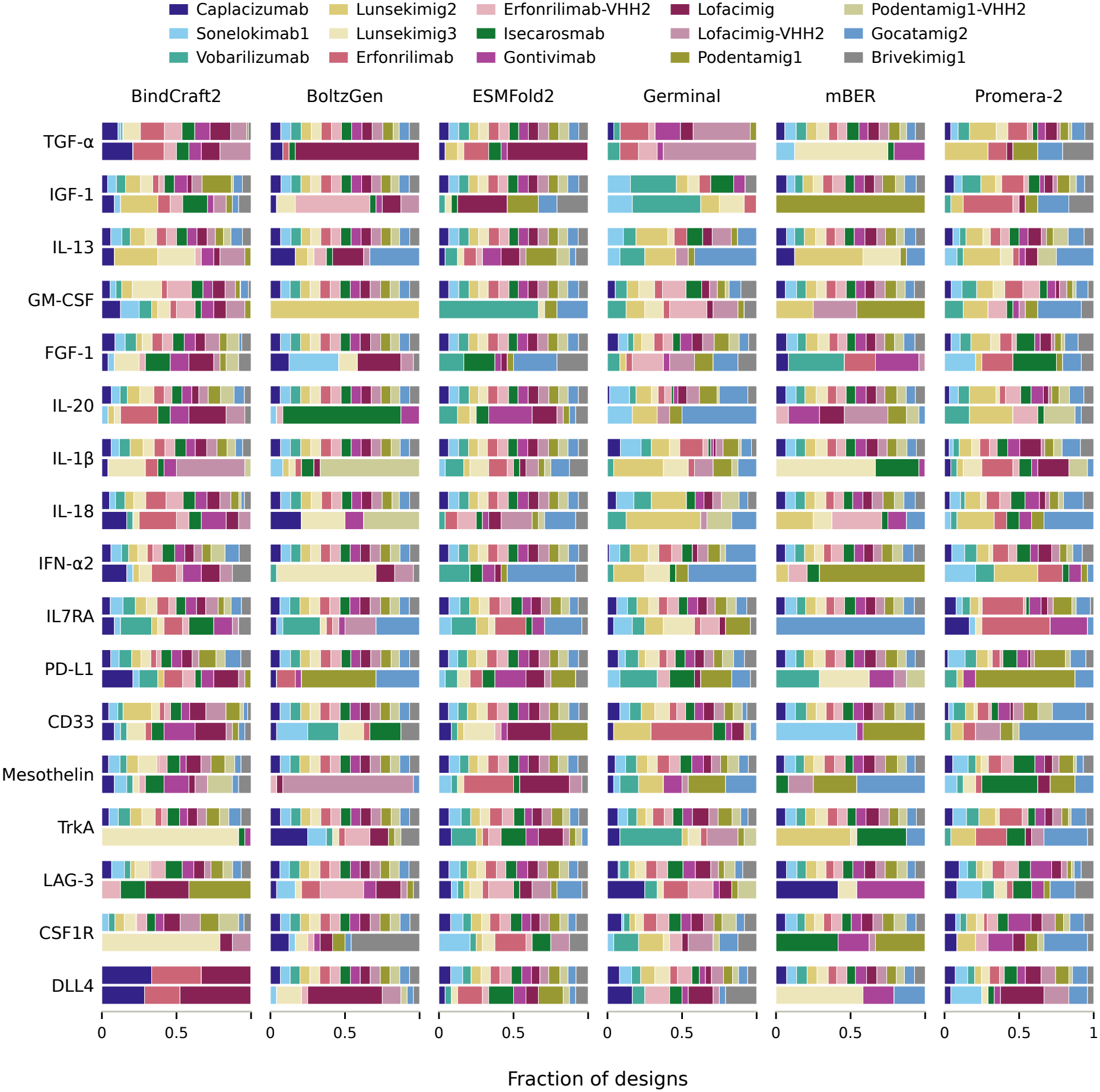
Framework usage by method and target. In each pair, the upper bar shows the design pool and the lower bar shows the selected panel. Targets are ordered by antigen length.

### B.2 Sequence and interface features

In this section, we ask whether design methods leave distinct sequence signatures when they start from the same set of frameworks. We also compare the selected designs’ predicted interfaces and measure how closely their CDR sequences resemble those of natural VHHs in SAbDab.

**Figure B3.**
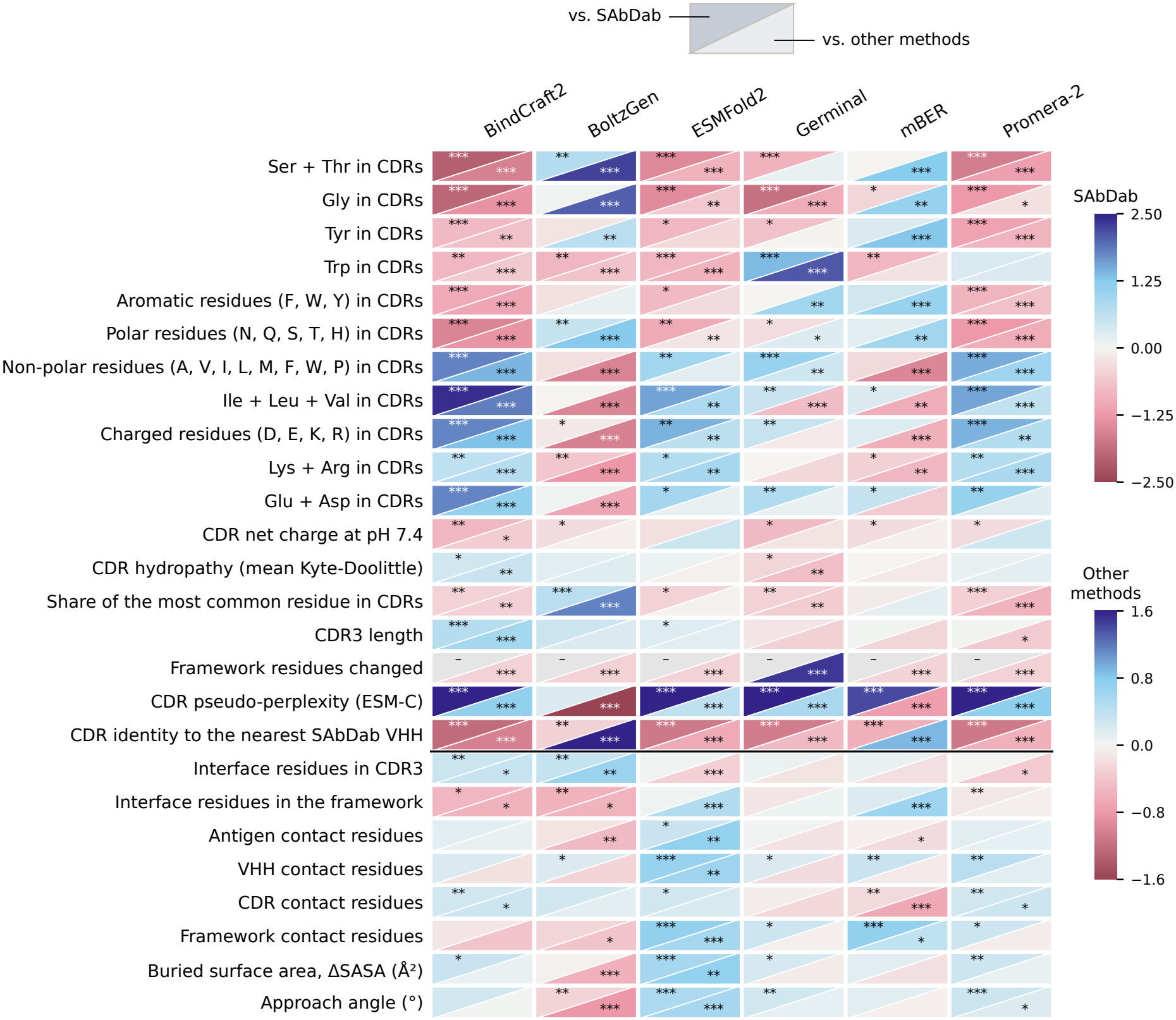
Sequence and interface features of selected designs. The SAbDab comparison uses the method’s median minus the mean of camelid VHHs, in SAbDab standard deviations [31, 32]. Each method is compared with the other five in standard deviations after centering each feature on its target mean. A dash denotes a feature without a SAbDab counterpart. Interface features use one Mol-1 cofold per design, except contact shares, which use five Mol-1 samples. The sequence reference has 1,109 SAbDab VHHs, with 1,103 used for charge, hydropathy and pseudo-perplexity and 1,011 distinct CDR sets used for nearest-neighbor identity (Methods). The interface reference has 883 natural complexes for contact shares and 896 for contact counts, buried surface area and approach angle. Asterisks show two-sided Wilcoxon signed-rank tests across the 17 benchmark targets. Tests compare per-target medians with the SAbDab mean or per-target means with those of the other methods. Benjamini–Hochberg adjustment is applied separately to the two comparisons (* *q <* 0.05, ** *q <* 0.01, *** *q <* 0.001).

#### Predicted interfaces

ESMFold2 had the largest median buried surface area at the predicted VHH–antigen interface (2009 Å^2^), and BoltzGen had the smallest (1596 Å^2^). ESMFold2 also contacted more antigen residues per design, with a median of 26 compared with 21 for BoltzGen (Figure B3). A residue counts as a contact if any heavy atom lies within 5 Å of the other chain. To compare where those contacts fall on natural VHHs, we used each VHH’s highest-resolution SAbDab complex with a protein antigen. We excluded 76 of 959 complexes because we could not match their chains or CDRs to the structure.

#### Method classifier

A random forest predicted the design method on targets held out of training. Balanced accuracy, which weights the six methods equally, was 64% for selected designs and 71% for pool designs, against a chance baseline of 17%. The classifier used 27 features covering CDR length, amino acid composition and hydropathy, charge of the CDRs and whole VHH, and the number of framework substitutions. We withheld framework identity. We ran separate five-fold cross-validations for the 2,437 selected designs and 28,874 pool designs, keeping all designs for a target in the same fold. We sampled up to 300 pool designs per method and target. Each forest used 400 trees, a minimum leaf size of 3 and balanced class weights.

#### Similarity to natural CDRs

BoltzGen produced CDRs most similar to those of natural VHHs in SAbDab (Figure B3). We globally aligned each design’s concatenated CDRs to find its nearest distinct SAbDab match (Methods). Median identity to that match was 57% for BoltzGen, compared with 41–52% for the five hallucination methods. Among distinct SAbDab CDR sets, median identity to the nearest other set was 60%. Among design methods, BoltzGen also had the lowest ESM-C masked pseudo-perplexity, meaning the model assigned higher probability to its CDR residues in sequence context. The medians were 8.0 for BoltzGen, 6.9 for SAbDab and 12.6–20.5 for the hallucination methods.

#### CDR residues by position

The similarity extends to individual loop positions. For example, BoltzGen often retains Gly at IMGT position 27 and Tyr at 117, both common near the ends of SAbDab loops. Across 38 positions, BoltzGen had the smallest difference from SAbDab in residue frequencies, with a mean Jensen–Shannon divergence of 0.18 bits per position (Figure B4). In contrast, the hallucination methods had an average of 0.23 bits per position. We calculated divergence where at least 20 sequences in each set occupied a position. The logos and divergence estimates use anchor-based CDR assignments and exclude 8 Germinal designs.

**Figure B4.**
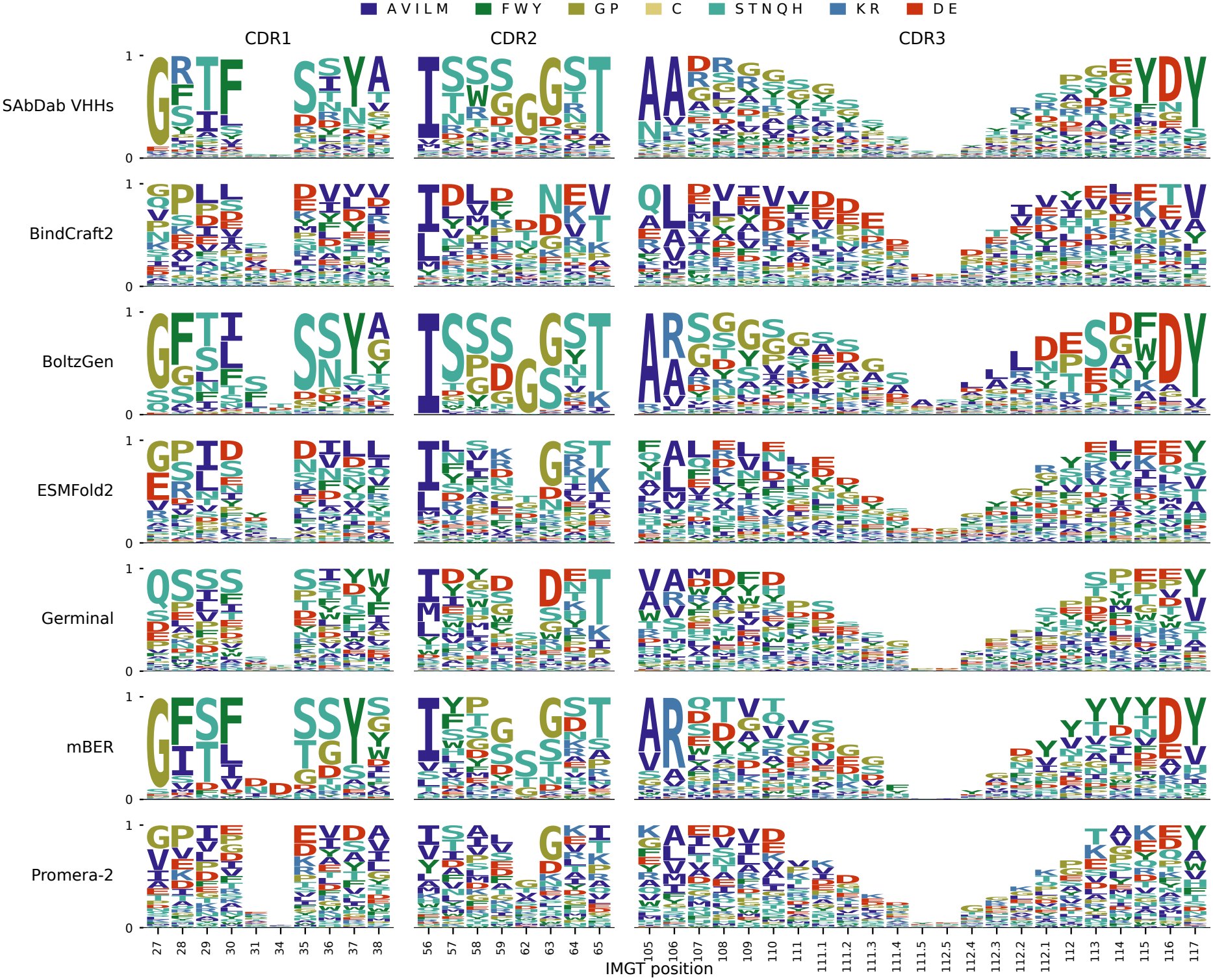
CDR sequences of each method against natural VHHs, by IMGT position. Sequence logos of 1,109 distinct camelid VHHs in SAbDab [31, 32] and each method’s 24 selected designs per target on the 17 benchmark targets. Letter height is the fraction of all sequences in a set with that residue at the position. A loop shorter than its IMGT range fills the positions from both ends, and a CDR3 longer than 13 residues takes insertions (111.1, 112.1 and onward) at its center. At least 30% of the sequences in one set must reach a position for it to be shown, except positions 34, 111.5 and 112.5, which are drawn at the right end of their loop and left out of the divergences in the text.

### B.3 Predicted panel structures

**Figure B5.**
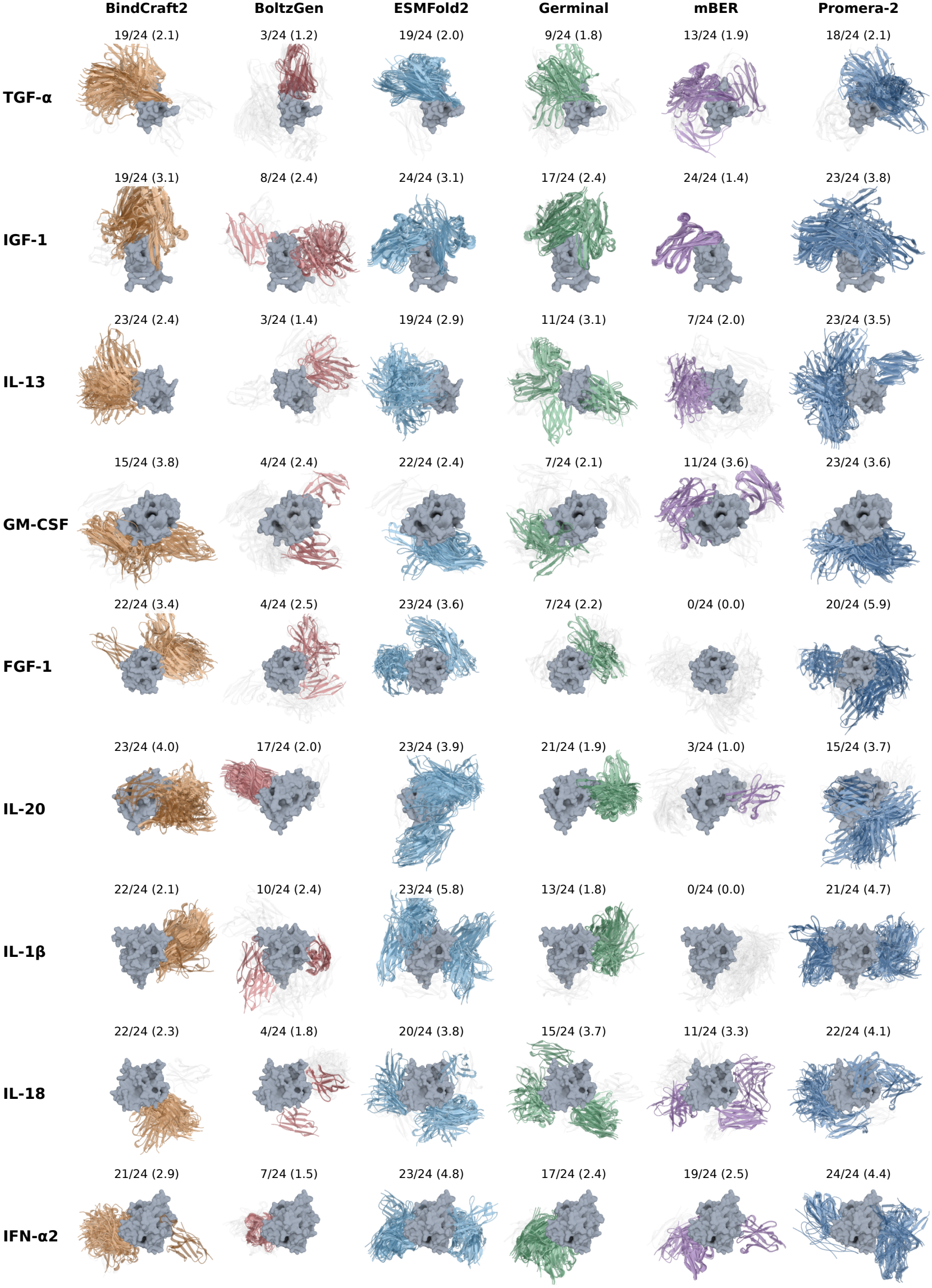
B5. Mol-1 predicted structures of experimentally tested panels. One Mol-1 prediction per selected design, aligned on the antigen chain. Color marks designs with Mol-1 ipTM of at least 0.7. Counts give those designs over all designs shown, with epitope Vendi scores of the colored designs (the effective number of distinct epitopes among them; Methods) in parentheses.

**Figure B6.**
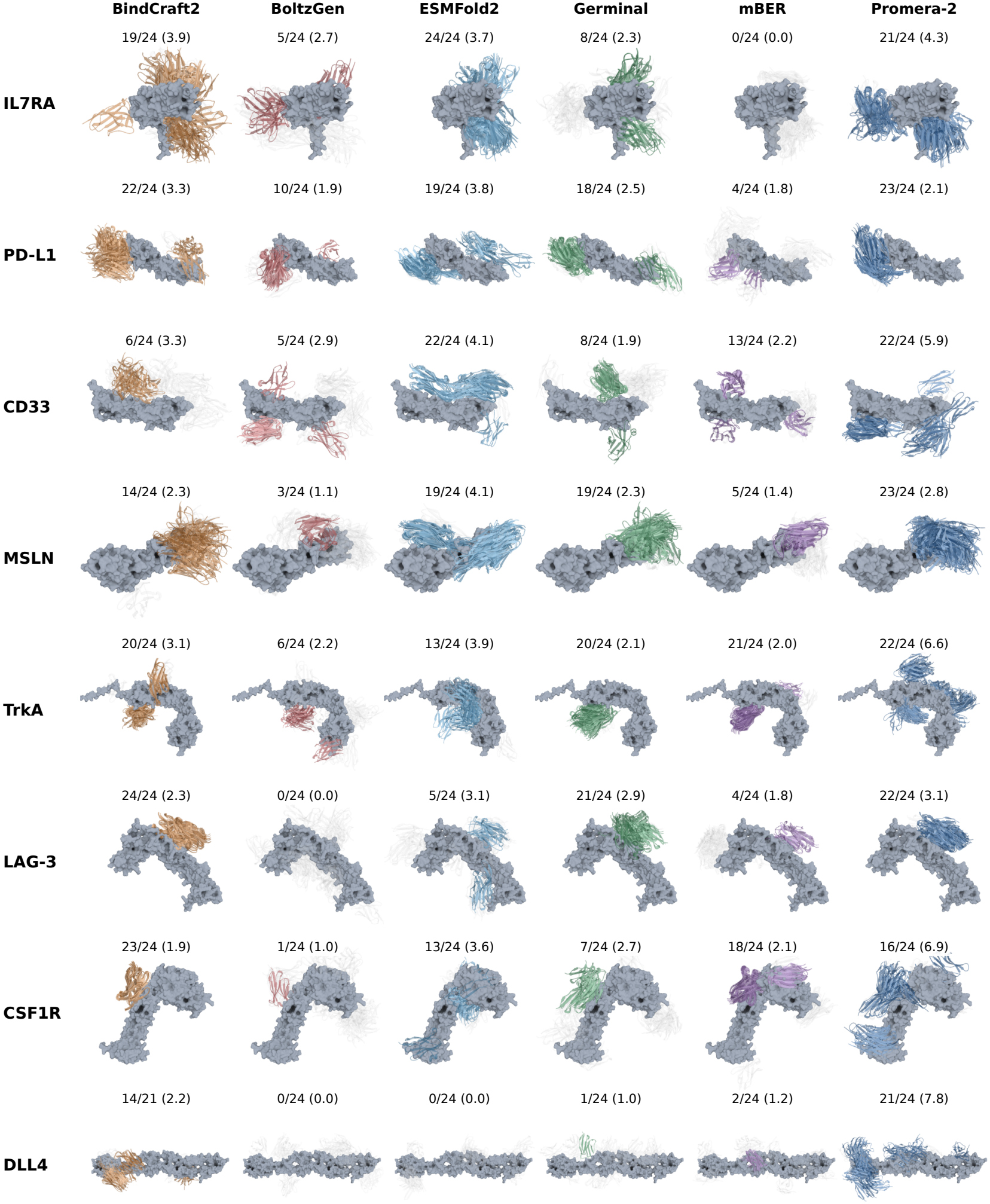
Mol-1 predicted structures of experimentally tested panels. One Mol-1 prediction per selected design, aligned on the antigen chain. Color marks designs with Mol-1 ipTM of at least 0.7. Counts give those designs over all designs shown, with epitope Vendi scores of the colored designs (the effective number of distinct epitopes among them; Methods) in parentheses.

## C Method configurations and audits

### C.1 Configuration details

**Table C1.**
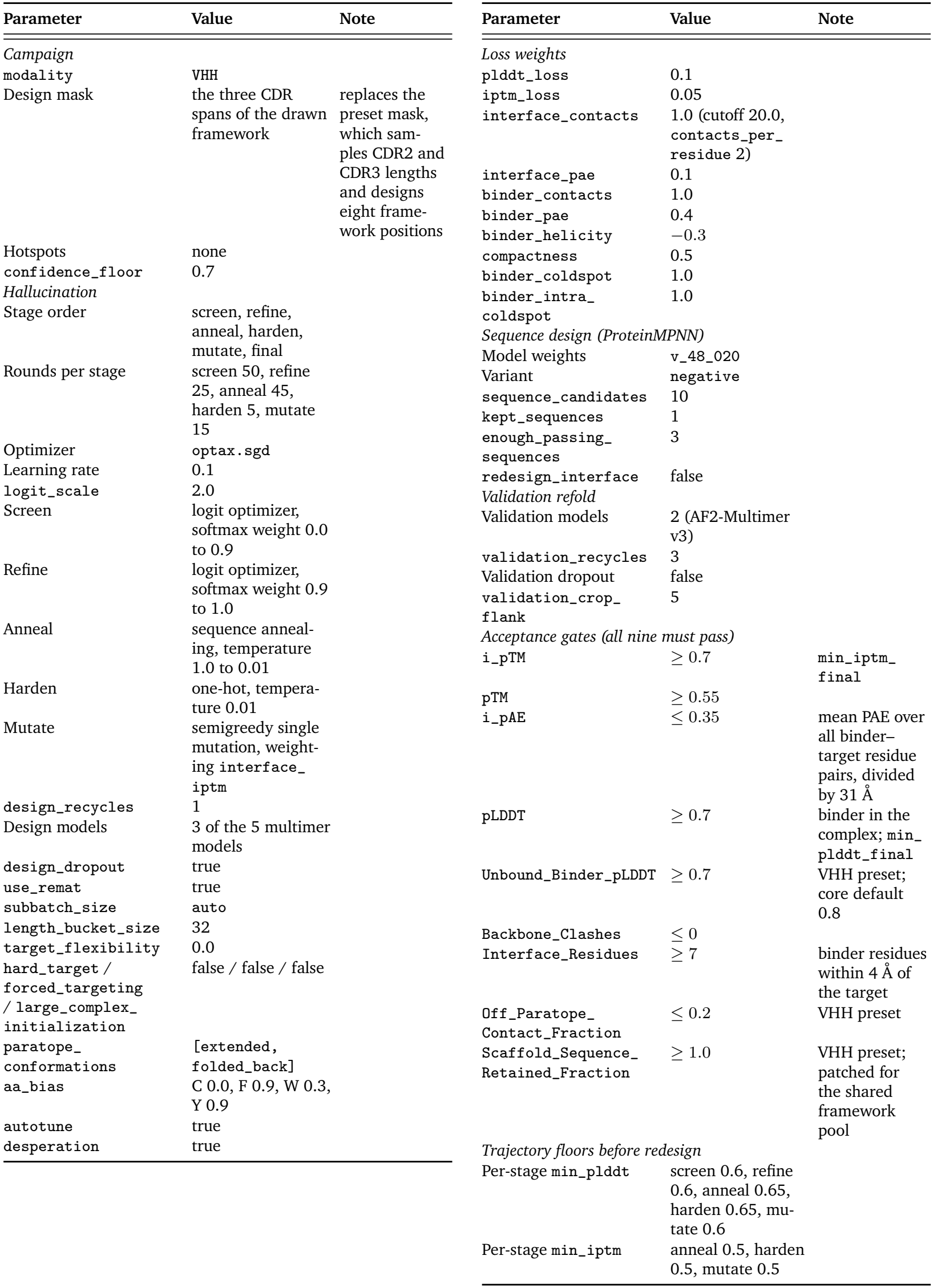
BindCraft2 parameters.

**Table C2.**
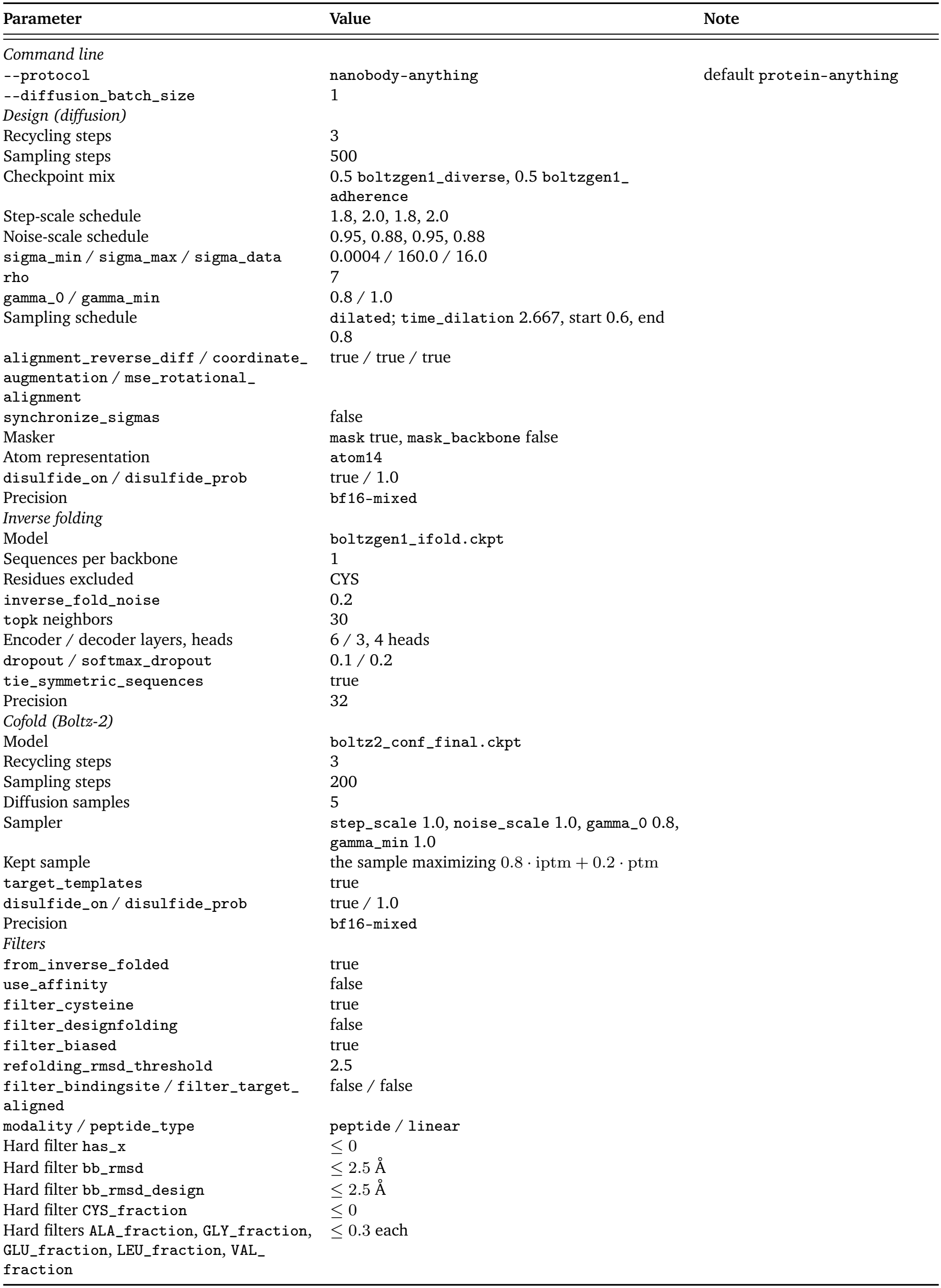
BoltzGen parameters.

| **Parameter** | **Value** | **Note** |
|---|---|---|
| *Command line* |  |  |
| --protocol | nanobody-anything | default protein-anything |
| --diffusion_batch_size | 1 |  |
| *Design (diffusion)* |  |  |
| Recycling steps | 3 |  |
| Sampling steps | 500 |  |
| Checkpoint mix | 0.5 boltzgen1_diverse, 0.5 boltzgen1_adherence |  |
| Step-scale schedule | 1.8, 2.0, 1.8, 2.0 |  |
| Noise-scale schedule | 0.95, 0.88, 0.95, 0.88 |  |
| sigma_min / sigma_max / sigma_data | 0.0004 / 160.0 / 16.0 |  |
| rho | 7 |  |
| gamma_0 / gamma_min | 0.8 / 1.0 |  |
| Sampling schedule | dilated; time_dilation 2.667, start 0.6, end 0.8 |  |
| alignment_reverse_diff / coordinate_augmentation / mse_rotational_alignment | true / true / true |  |
| synchronize_sigmas | false |  |
| Masker | mask true, mask_backbone false |  |
| Atom representation | atom14 |  |
| disulfide_on / disulfide_prob | true / 1.0 |  |
| Precision | bf16-mixed |  |
| *Inverse folding* |  |  |
| Model | boltzgen1_ifold.ckpt |  |
| Sequences per backbone | 1 |  |
| Residues excluded | CYS |  |
| inverse_fold_noise | 0.2 |  |
| topk neighbors | 30 |  |
| Encoder / decoder layers, heads | 6 / 3, 4 heads |  |
| dropout / softmax_dropout | 0.1 / 0.2 |  |
| tie_symmetric_sequences | true |  |
| Precision | 32 |  |
| *Cofold (Boltz-2)* |  |  |
| Model | boltz2_conf_final.ckpt |  |
| Recycling steps | 3 |  |
| Sampling steps | 200 |  |
| Diffusion samples | 5 |  |
| Sampler | step_scale 1.0, noise_scale 1.0, gamma_0 0.8, gamma_min 1.0 |  |
| Kept sample | the sample maximizing 0.8 · iptm + 0.2 · ptm |  |
| target_templates | true |  |
| disulfide_on / disulfide_prob | true / 1.0 |  |
| Precision | bf16-mixed |  |
| *Filters* |  |  |
| from_inverse_folded | true |  |
| use_affinity | false |  |
| filter_cysteine | true |  |
| filter_designfolding | false |  |
| filter_biased | true |  |
| refolding_rmsd_threshold | 2.5 |  |
| filter_bindingsite / filter_target_aligned | false / false |  |
| modality / peptide_type | peptide / linear |  |
| Hard filter has_x | ≤ 0 |  |
| Hard filter bb_rmsd | ≤ 2.5 Å |  |
| Hard filter bb_rmsd_design | ≤ 2.5 Å |  |
| Hard filter CYS_fraction | ≤ 0 |  |
| Hard filters ALA_fraction, GLY_fraction, GLU_fraction, LEU_fraction, VAL_fraction | ≤ 0.3 each |  |

**Table C3.**
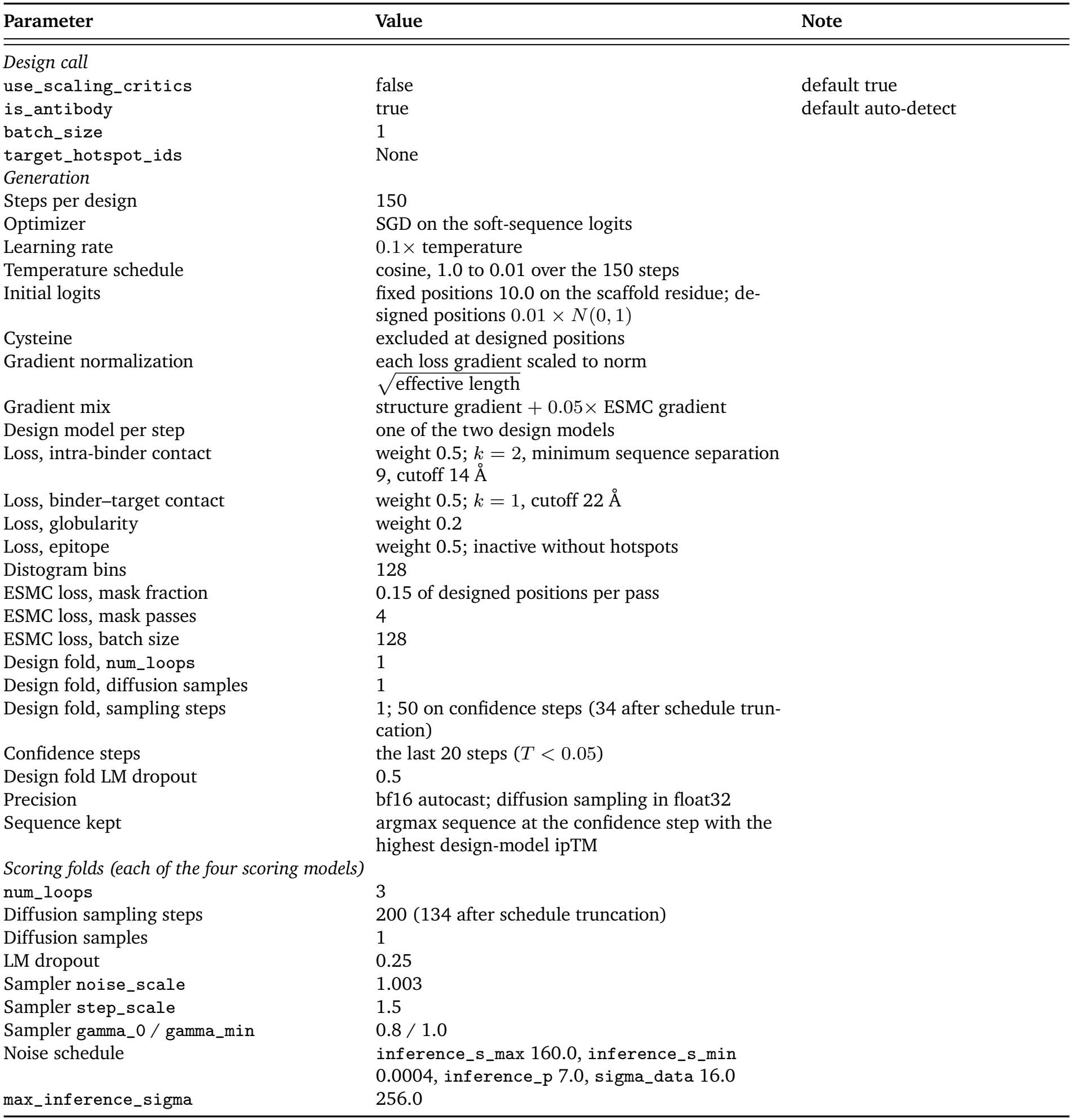
ESMFold2 parameters.

**Table C4.** Germinal parameters.

| **Parameter** | **Value** | **Note** |
|---|---|---|
| *Run* |  |  |
| run configuration | vhh |  |
| type | nb |  |
| *Hallucination (AF2-Multimer)* |  |  |
| use_multimer_design | true |  |
| design_models | [0,1,2,3,4] |  |
| num_models / sample_models | 1 / true |  |
| num_recycles_design | 3 |  |
| recycle_mode | last |  |
| best_metric | loss |  |
| optimizer | sgd |  |
| learning_rate | 0.1 |  |
| normalize_gradient | true |  |
| linear_lr_annealing / min_lr_scale | false / 0.01 |  |
| grad_merge_method | pcgrad |  |
| logits_steps | 65 |  |
| softmax_steps | 35 |  |
| search_steps | 10 |  |
| search_mutation_rate | 0.05 |  |
| seq_init_mode | [gumbel, soft] |  |
| omit_AAs | C |  |
| force_reject_AA | false |  |
| weights_plddt | 1.0 |  |
| weights_i_plddt | 1.0 |  |
| weights_pae_intra | 0.1 |  |
| weights_pae_inter | 0.5 |  |
| weights_iptm | 0.75 |  |
| weights_con_intra | 0.1 |  |
| weights_con_inter | 0.2 |  |
| weights_rg | 0.1 |  |
| weights_helix | 0.1 |  |
| weights_beta | 0.2 |  |
| use_termini_distance_loss | false |  |
| dgram_cce | 0.01 |  |
| Intra contacts | num 2, cutoff 14.0 Å, seqsep 9 |  |
| Inter contacts | num 10, cutoff 20.0 Å |  |
| framework_contact_loss / framework_contact_offset | true / 1 |  |
| ablm_model | iglm |  |
| ablm_scale | [0.2, 0.4, 0.4, 1.0] |  |
| ablm_temp | 0.6 |  |
| iglm_species | [HUMAN] |  |
| bias_redesign | 10 |  |
| use_pos_distance / clear_best | true / true |  |
| rm_template_seq / rm_template_sc | true / false |  |
| rm_binder / rm_binder_seq / rm_binder_sc | false / true / true |  |
| Hotspots | none | upstream ex-amples set them per target |
| seq_entropy_threshold | 0.10 |  |
| plddt_threshold | 0.82; 0.0 on 11 targets | relaxed on 11 targets |
| i_ptm_threshold | 0.68; 0.0 on 11 targets | as above |
| i_pae_threshold | 0.27; 1.0 or 10.0 on 11 targets | as above |
| **Parameter** | **Value** | **Note** |
| *Sequence design (AbMPNN)* |  |  |
| num_seqs | 40 |  |
| max_mpnn_sequences | 4 |  |
| sampling_temp | 0.2 |  |
| backbone_noise | 0.0 |  |
| omit_AAs | C |  |
| atom_distance_cutoff | 3.0 Å |  |
| *Cofold (Protenix) and relax* |  |  |
| structure_model | protenix |  |
| protenix_model_name | protenix_base_default_v1.0.0 |  |
| Samples per seed | 5 |  |
| Recycles | 10 |  |
| Diffusion steps | 200 |  |
| Inference dtype | bf16 |  |
| Seeds, initial / final cofold | 3 / 5 |  |
| af3_structure_select_mode | worst |  |
| msa_mode | target |  |
| protenix_use_msa | true |  |
| need_atom_confidence | true | default false; enables PAE output |
| multi_relax | false |  |
| FastRelax | max_iter 200, lbfgs_armijo_nonmonotone |  |
| clash_threshold | 2.4 Å |  |
| hotspot_distance_threshold / residue_contact_distance / min_cdr_hotspot_contacts | 5.3 Å / 6.0 Å / 3 |  |
| sap_limit_sasa / sap_patch_radius / sap_avg_sasa_patch_thr | 3.0 / 7.5 Å / 1.5 |  |
| *Initial filters* |  |  |
| clashes | < 1 |  |
| percent_interface_cdr | > 0.5 |  |
| interface_shape_comp | > 0.6 |  |
| Hotspot terms | removed | two default hotspot terms dropped |
| All initial filters | removed on the same 11 targets | so every com-pleted trajec-tory is cofolded and scored |
| *Final filters* |  |  |
| clashes | < 1 |  |
| percent_interface_cdr | ≥ 0.5 |  |
| interface_shape_comp | ≥ 0.6 |  |
| interface_hbonds | ≥ 3 |  |
| surface_hydrophobicity | ≤ 0.4 |  |
| interface_hydrophobicity | ≥ 45 |  |
| pdockq2 | > 0.23 |  |
| external_plddt | > 0.87 |  |
| external_iptm | > 0.74 |  |
| external_ptm | > 0.84 |  |
| external_pae | < 7.5 |  |
| sc_rmsd | not gated | default < 6.0 |
| binder_near_hotspot | removed | default true |
| cdr3_hotspot_contacts | removed | default > 0 |

**Table C5.** mBER parameters.

| **Parameter** | **Value** | **Note** |
|---|---|---|
| *Template stage* |  |  |
| target_hotspot_residues | None |  |
| hotspot_strategy | random |  |
| sasa_threshold | 50.0 Å<sup>2</sup> |  |
| distance_threshold | 25.0 Å |  |
| pae_threshold | 30.0 |  |
| include_surrounding_context | false |  |
| plm_model | esm2-650M |  |
| sampling_temperature | 0.1 |  |
| bias_temperature | 1.0 |  |
| omit_amino_acids | C |  |
| Binder template fold | NanoBodyBuilder2 |  |
| *Design model* |  |  |
| use_multimer_design | true (AF2-Multimer v3) |  |
| design_models | [1,2,3,4]; one sampled per step |  |
| num_recycles_design | 3 |  |
| recycle_mode | last |  |
| best_metric | loss |  |
| use_bfloat16 / use_remat | true / true |  |
| mask_binder_variable_template | true |  |
| rm_aa | C |  |
| norm_seq_grad | true |  |
| Dropout | on in gradient phases, off in the semigreedy phase |  |
| *Schedule, optimizer and loss* |  |  |
| soft_iters | 65 |  |
| early_stopping | true |  |
| early_stop_iptm | 0.7 |  |
| early_stop_fraction | 0.6 |  |
| temp_iters | 25 |  |
| hard_iters | 0 |  |
| pssm_iters | 10 |  |
| greedy_tries | 10 |  |
| update_esm_bias | false |  |
| optimizer_type | schedule_free_sgd |  |
| optimizer_learning_rate | 0.4 |  |
| optimizer_b1 / b2 / eps | 0.9 / 0.999 / 10<sup>−8</sup> |  |
| optimizer_weight_decay | None |  |
| optimizer_weight_lr_power | 2.0 |  |
| optimizer_warmup_steps | None |  |
| Loss con | 0.4; num 2, cutoff 14.0 Å, seqsep 9 |  |
| Loss i_con | 0.5; num 2, cutoff 20.0 Å |  |
| Loss pae / i_pae | 0.8 / 1.0 |  |
| Loss rg | 0.3 |  |
| Loss i_ptm | 0.1 |  |
| Loss plddt | 0.1 |  |
| Loss seq_ent | 0.1 |  |
| Loss hbond | 2.5 |  |
| Loss salt_bridge | 2.0 |  |
| Loss dgram_cce, rmsd, fape | 0.0 |  |
| *Evaluation refold* |  |  |
| eval_models | [0] (model_1_multimer_v3) |  |
| num_recycles_eval | 3 |  |
| Monomer fold | NanoBodyBuilder2 |  |
| AMBER relax | max_iterations 0, tolerance 2.39, stiffness 10.0, max_outer_iterations 3 |  |
| *Gate* |  |  |
| min_iptm | 0.75 |  |
| min_plddt | 0.70 |  |

**Table C6.** Promera-2 parameters.

| **Parameter** | **Value** | **Note** |
|---|---|---|
| *Design* |  |  |
| design.strategy | probs (projected gradient descent on the proba-bility simplex) |  |
| design.objective | cdr_iptm (interface ipTM over CDR–target pairs) |  |
| design.steps | 150 |  |
| design.probs.step_scale | 0.05 |  |
| design.probs.step_follows_temperature | false |  |
| design.probs.init_noise | 0.01 |  |
| Temperature schedule | cosine, 1.0 to 0.01 over the 150 steps |  |
| checkpoint_selection | seeded_uniform_per_step over two generation checkpoints |  |
| design.recycling_steps | 1 |  |
| design.lm_dropout | 0.5 |  |
| esm_mode / query_profile_policy / design_msa | argmax / argmax / query_only |  |
| design.confidence_weight | 1.0 |  |
| design.selection | minimum_soft_objective_then_argmax |  |
| design.allow_cysteine | false |  |
| amp | bf16 |  |
| epitope.weight | 0.0 |  |
| *Refinement* |  |  |
| refine.strategy | probs |  |
| refine.n_fork | 4 (40 shared steps, then 40 steps on each of 4 branches) |  |
| design.steps | 80 |  |
| Temperature | min 0.01, max 1.15, apex_fraction 0.5 |  |
| logit.one_hot_init_scale | 0.8 |  |
| probs.step_scale | 0.1 |  |
| probs.clip | 1.0 |  |
| probs.sharpen | true |  |
| probs.step_follows_temperature | true |  |
| design.recycling_steps | 1 |  |
| design.lm_dropout | 0.5 |  |
| design.objective | cdr_iptm |  |
| design.confidence_weight | 1.0 |  |
| design.allow_cysteine | false |  |
| *Scoring* |  |  |
| Scoring checkpoints | 4 |  |
| Metrics per checkpoint | iptm, cdr_iptm, ipsae, cdr_ipsae |  |
| IPSAE_PAE_CUTOFF | 10.0 |  |
| scoring.recycling_steps | 4 |  |
| scoring.lm_dropout | 0.0 |  |
| scoring.seed | 0 |  |
| scoring.amp | bf16 |  |
| CONTACT_CUTOFF | 12.0 Å |  |
| *Refinement eligibility gate* |  |  |
| Footprint | target residues with contact probability ≥ 0.7, on the target surface |  |
| Target surface | relative SASA ≥ 0.25 (1.4 Å probe) |  |
| Pairwise agreement | mean of the six pairwise footprint Jaccard values ≥ 0.7 |  |
| Consensus footprint | residues contacted by ≥ 3 of 4 checkpoints; non-empty |  |

**Table C7.** RFD4-Proteina parameters.

| **Parameter** | **Value** | **Note** |
|---|---|---|
| *Generation* |  |  |
| Recipe | antibody_design, --config-name vhh |  |
| nsteps | 60 |  |
| Recycle strategy | high/front_loaded |  |
| n_recycle_schedule | [[10,9],[10,8],[10,5],[20,3],[10,2]] |  |
| condition_on_recycle_remaining | true |  |
| guidance_w | 1.0 |  |
| sampling_mode | vf_tsr |  |
| Sampler, bb_ca | log schedule *p* = 2; tsr_k 16, tsr_sigma 3 |  |
| Sampler, local_latents | power schedule *p* = 2; tsr_k 4, tsr_sigma 12 |  |
| sc_scale_noise / t_lim_ode | 1.0 / 0.95 |  |
| thinking_level | high |  |
| precision | bf16-mixed |  |
| torch_deterministic | false |  |
| batch_size | 8 |  |
| Hotspots | off | default samples 2–3 hotspots |
| Inline refold metrics | removed | default AlphaFold3 oracle; re-placed by the OpenFold3 cofold |
| *Cofold (OpenFold3)* |  |  |
| Checkpoint | of3-ob-2025-06-30-174k.pt |  |
| --num-diffusion-samples | 5 |  |
| --num-model-seeds | 1 | default unset |
| Recycles | 3 |  |
| Diffusion steps | 200 |  |
| --use_tf32 | true |  |
| --use-templates | true | no upstream default |
| --use-msa-server | false | no upstream default; pre-computed MSA |
| Sample used for scoring | of the 5 samples, the one with the highest chain_pair_iptm | no upstream default |
| of3_interface_pae | minimum binder–target cross-block PAE on that sample | same reduction as the authors’ min_ipae_coi |
| *Gate* |  |  |
| Gate | of3_interface_pae ≤ 2.0 | the authors’ scRMSD ≤ 2.0 Å term is dropped |

### C.2 Compute audit

We compare recorded GPU time with the planned budget and examine how much of Germinal’s completed work was available when we selected designs for SPR.

**Table C8.**
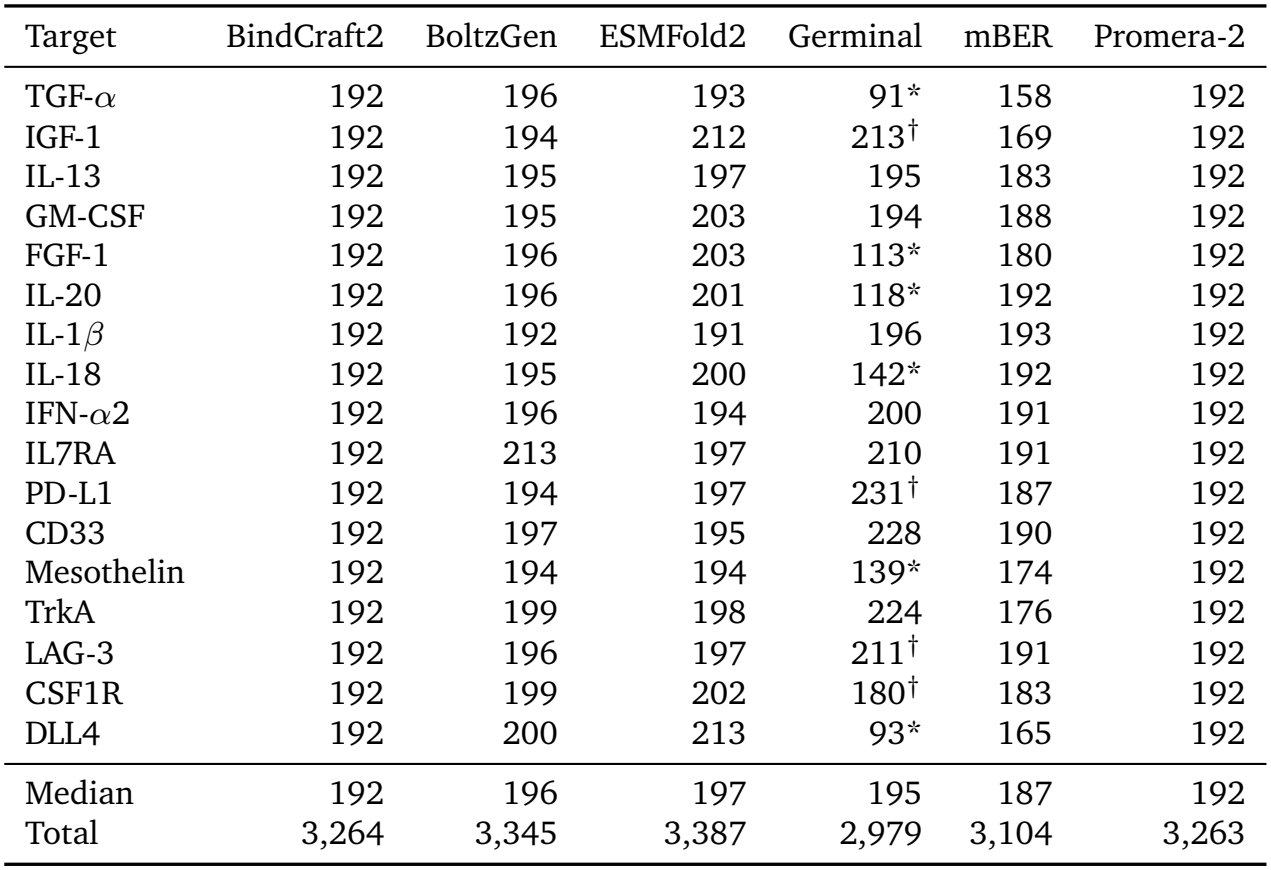
GPU-hours per method and target. H100 GPU-hours recorded for each method’s design run on the 17 benchmark targets, against a budget of 192 per method and target. Targets are ordered by antigen length. Asterisks mark Germinal runs billed below 75% of the budget. Daggers mark Germinal runs billed above that with effective GPU-hours below it (Table C9).

#### Germinal

On 10 of the 17 benchmark targets, less than 75% of the budgeted compute contributed designs that ended up in the final selection pool (Table C9). We estimate this compute as effective GPU-hours. Each Germinal worker kept a clock of its generation time and recorded the clock value with every design. For a worker with consistent records, where every saved structure has a design record and the clock agrees with the worker’s last progress report, we take the last clock value. For any other worker we take the clock value of its last design in the pool. The 10 targets have 69–134 effective GPU-hours, and we outline them in red in Figure 2A and Figure 3A.

The shortfalls have two causes. On TGF-*α*, FGF-1, IL-20, IL-18, Mesothelin and DLL4, the run was billed less than 75% of the budget because the run or many of its workers stopped early and were uncaught until after panels were sent for testing, either due to a stopped run, out-of-memory failures or worker crashes. On IGF-1, PD-L1, LAG-3 and CSF1R, the run was billed more than 75% of the budget but part of its output did not reach the pool of sequences from which the panel was selected, due to more than one process writing to the same worker directory. The design records and clock of one process replaced those of the other while the saved structures of both remained. Table C9 shows this as more structure files than designs in the pool. CD33 also lost designs this way, but its effective compute remains above the threshold.

**Table C9.**
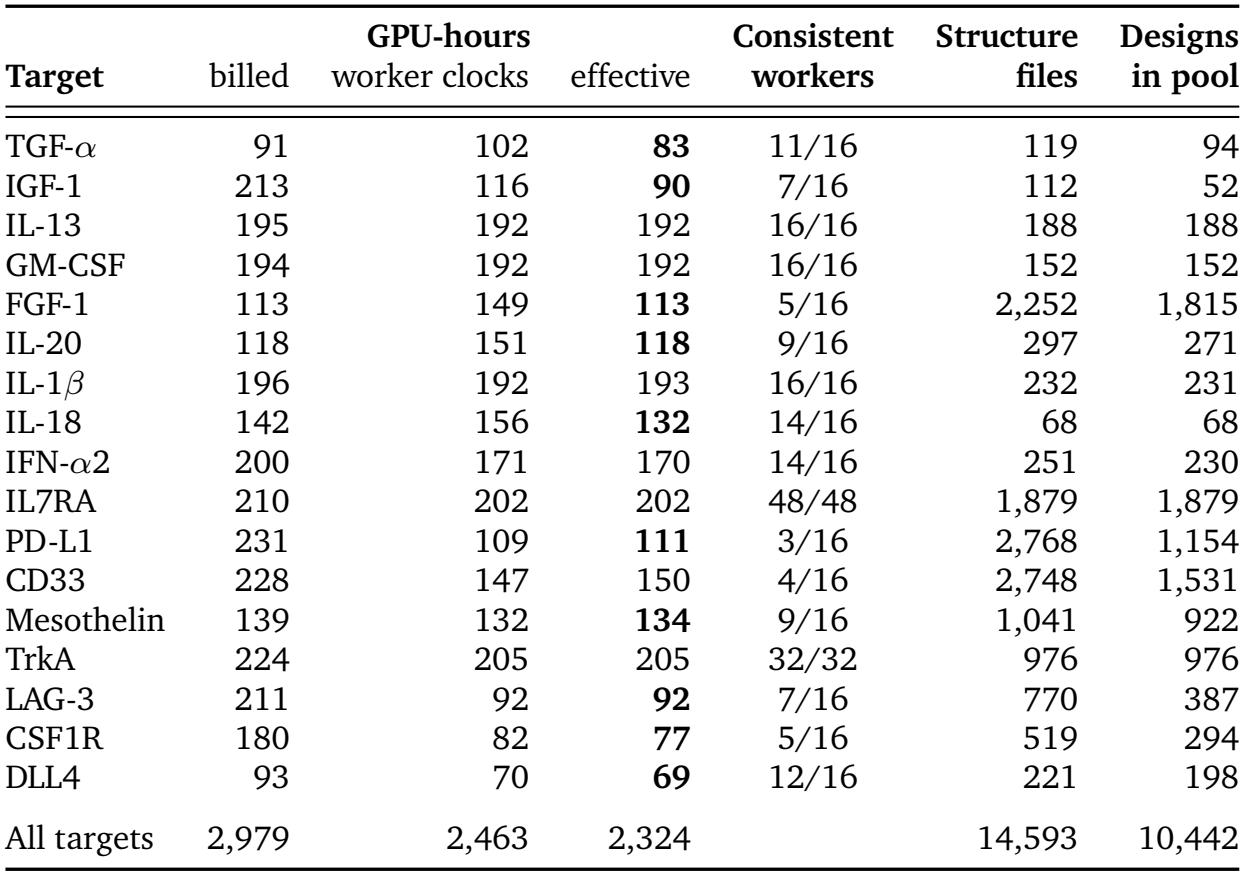
Germinal compute and designs on the 17 benchmark targets. Billed hours report total compute hours spent running the method. Worker clocks sum the last clock value of each worker. Effective hours estimate the compute behind the pool, and bold values fall below 75% of the budget. Consistent workers have a designed sequence for every structure file and a clock that agrees with their last progress report. Structure files count saved designs, and designs in pool count the sequences used for selection. Totals sum the unrounded values.

|  | **GPU-hours** |  |  | **Consistent** | **Structure** | **Designs** |
| **Target** | billed | worker clocks | effective | **workers** | **files** | **in pool** |
|---|---|---|---|---|---|---|
| TGF-α | 91 | 102 | **83** | 11/16 | 119 | 94 |
| IGF-1 | 213 | 116 | **90** | 7/16 | 112 | 52 |
| IL-13 | 195 | 192 | 192 | 16/16 | 188 | 188 |
| GM-CSF | 194 | 192 | 192 | 16/16 | 152 | 152 |
| FGF-1 | 113 | 149 | **113** | 5/16 | 2,252 | 1,815 |
| IL-20 | 118 | 151 | **118** | 9/16 | 297 | 271 |
| IL-1β | 196 | 192 | 193 | 16/16 | 232 | 231 |
| IL-18 | 142 | 156 | **132** | 14/16 | 68 | 68 |
| IFN-α2 | 200 | 171 | 170 | 14/16 | 251 | 230 |
| IL7RA | 210 | 202 | 202 | 48/48 | 1,879 | 1,879 |
| PD-L1 | 231 | 109 | **111** | 3/16 | 2,768 | 1,154 |
| CD33 | 228 | 147 | 150 | 4/16 | 2,748 | 1,531 |
| Mesothelin | 139 | 132 | **134** | 9/16 | 1,041 | 922 |
| TrkA | 224 | 205 | 205 | 32/32 | 976 | 976 |
| LAG-3 | 211 | 92 | **92** | 7/16 | 770 | 387 |
| CSF1R | 180 | 82 | **77** | 5/16 | 519 | 294 |
| DLL4 | 93 | 70 | **69** | 12/16 | 221 | 198 |
| All targets | 2,979 | 2,463 | 2,324 |  | 14,593 | 10,442 |

### C.3 Selection audit

We examine how we filled the SPR panels when too few designs passed a method’s filters. Three methods apply a pass/fail gate before ranking designs: BindCraft2, Germinal and mBER.

#### BindCraft2

No design passed all filters on 4 targets (CSF1R, DLL4, LAG-3 and TrkA). We ranked refolded designs with positive ipDAE by ipTM and tested 93 of them, including 21 of the 30 designs on DLL4. These panels yielded 25 binders, 22 of them on LAG-3. Of the 312 tested designs that passed the filters, 31 bound.

Across the 249,700 refolded designs with an interface on all 20 design targets, ipDAE has a Spearman correlation of 0.80 with ipTM and −0.63 with ipAE (Table C10).

#### mBER

All 408 selected designs pass its filters.

**Table C10.** Median ipDAE of BindCraft2’s refolded designs by ipTM, over all designs with an interface on all 20 design targets.

| **ipTM** | **Designs** | **Median ipDAE** |
|---|---|---|
| up to 0.3 | 11,486 | 0.01 |
| 0.3–0.5 | 23,840 | 0.02 |
| 0.5–0.6 | 34,530 | 0.05 |
| 0.6–0.7 | 85,354 | 0.09 |
| 0.7–0.75 | 33,041 | 0.11 |
| 0.75–0.8 | 34,239 | 0.14 |
| 0.8–0.85 | 23,330 | 0.19 |
| above 0.85 | 3,880 | 0.25 |

#### Germinal

No design in the selection pools passed all 11 filters. We therefore tested the 24 distinct designs with the highest Protenix-v1 ipTM for each target. In the counted-subset analysis, we applied only the gate’s ipTM cutoff of 0.74. Of the 408 tested designs in the primary binding analysis, 152 scored above that cutoff, including all 5 binders (Table A1).

### C.4 Antigen constructs in Chai-2 and BoltzGen

We cross-referenced the 52 reagent IDs in Table S5 of the Chai-2 technical report [1] with Sino Biological’s product descriptions and historical catalog and took the BLI assay orientation from Section S5.2 of the same report. Nineteen reagents carried an IgG1 Fc tag, 17 human and two mouse. Seventeen of those were used in solution, and two (CALR and S100B) were immobilized. Eight reagents carried a GST tag. Six of those were used in solution, and two (1433B and UNG) were immobilized (Table C11).

For BoltzGen’s ten low-homology targets, the catalog IDs and tags describe the reagents listed by Sino Biological. The same ten catalog IDs appear in Table 3 of the BoltzProt-1 report [3]. The panel includes two Fc fusions (AMBP and MZB1) and two GST fusions (HNMT and METTL16). Both tags can introduce avidity effects when the antigen is in solution [14, 15]. The orientation column follows the primary screen described in the revised BoltzGen report [6].

**Table C11.** Antigen reagents for Chai-2 and BoltzGen. Red text marks Fc and GST fusions that could introduce avidity effects in a soluble-antigen assay. Cleaved indicates that the affinity tag was removed during preparation. Unspecified indicates that the vendor did not report an affinity tag on the final reagent. We could not verify the exact NTF3 catalog item. Biotinylation is recorded separately from affinity-tag status.

| **Chai-2 antibody benchmark** |  |  |  |  |  |  |  |
| Target | Catalog ID | Tag | Antigen | Target | Catalog ID | Tag | Antigen |
|---|---|---|---|---|---|---|---|
| 1433B | 10843-H09E-B | GST | Immobilized | NTM1A | 11222-HNCE | Cleaved | In solution |
| 1433E | 50691-M09E | GST | In solution | ONCM | 50112-MNAE-B | Unspecified | Immobilized |
| AHSP | 14391-HNAE | None | In solution | PARVA | 13919-H09E | GST | In solution |
| AMBP | 13141-H05H1 | Mouse Fc | In solution | PD1L2 | 10292-H02H | Human Fc | In solution |
| CALR | 13539-H02H | Human Fc | Immobilized | PIN1 | 10282-HNCE | Cleaved | In solution |
| CD226 | 10565-H02H | Human Fc | In solution | PRL | 10275-HNAE-B | Unspecified | Immobilized |
| CEAM6 | 10823-H08H-B | His | Immobilized | PTN2 | 10570-HNCB | Cleaved | In solution |
| CRTAM | 11975-H08H-B | His | Immobilized | RNF43 | 16108-H02H | Human Fc | In solution |
| CSF1 | 11792-H02H | Human Fc | In solution | RSPO1 | 11083-HNAS | None | In solution |
| DAF | 10101-H02H | Human Fc | In solution | S100B | 10181-H01H-B | Human Fc | Immobilized |
| EFNA1 | 10882-H02H | Human Fc | In solution | S10A4 | 10185-H01H | Human Fc | In solution |
| EFNA5 | 10192-H02H | Human Fc | In solution | SAE1 | 13921-HNCB | Cleaved | In solution |
| EFNB2 | 10881-HCCH | Cleaved | In solution | SOMA | 16122-HNCE | Cleaved | In solution |
| EPCR | 13320-H02H | Human Fc | In solution | SORCN | 14547-HNCB | Cleaved | In solution |
| FCG3B | 11046-H27H-B | AVI + His | Immobilized | STC2 | 13653-H02H | Human Fc | In solution |
| FGFR1 | 10616-H02H | Human Fc | In solution | SYUA | 12093-HNAE | None | In solution |
| FST | 10685-H02H | Human Fc | In solution | TACT | 11202-H08H-B | His | In solution |
| HDAC8 | 10864-H09B | GST | In solution | TF65 | 12054-H09E | GST | In solution |
| IL1R1 | 10126-H02H | Human Fc | In solution | TNFL4 | 13127-H04H | Mouse Fc | In solution |
| IL20 | 13060-HNAE | None | In solution | TNFL9 | 15693-H01H | Human Fc | In solution |
| IL3 | 11858-HNAE | None | In solution | UBC9 | 13205-HNCE | Cleaved | In solution |
| LEP | 10221-HNAE | None | In solution | UBE2B | 51243-MNCE | Cleaved | In solution |
| MK08 | 10795-H09B | GST | In solution | UBP7 | 11681-HNCB | Cleaved | In solution |
| MMP2 | 10082-HNAH | None | In solution | UNG | 12939-H09E-B | GST | Immobilized |
| NECT1 | 11611-H02H | Human Fc | In solution | VATF | 15605-H09E | GST | In solution |
| NTF3 | 10286-HNAE-B | Unverified | Immobilized | XIAP | 10606-H17E | AVI | In solution |
| **BoltzGen low-homology panel** |  |  |  |  |  |  |  |
| Target | Catalog ID | Tag | Antigen | Target | Catalog ID | Tag | Antigen |
| AMBP | 13141-H05H1 | Mouse Fc | In solution | MZB1 | 15682-H02H | Human Fc | In solution |
| GM2A | 13246-H08B | His | In solution | ORM2 | 13299-H08H | His | In solution |
| HNMT | 13096-H09E | GST | In solution | PHYH | 13368-HNAE | None | In solution |
| IDI2 | 15292-H07E | His | In solution | PMVK | 14583-H07E | His | In solution |
| METTL16 | M336-380G | GST | In solution | RFK | 13881-H07E | His | In solution |

